# A peptide foundation model transfers across the MHC class I pathway and improves neoantigen prioritization

**DOI:** 10.64898/2026.12.21.775894

**Authors:** Minuk Ma, Jiarui Ding

**Affiliations:** Department of Computer Science, University of British Columbia, Vancouver, British Columbia, Canada, V6T 1Z4

**Keywords:** antigen presentation, peptide foundation model, self-supervised pretraining, transfer learning, immunogenicity, neoantigen prioritization

## Abstract

Identifying tumor-derived peptides that activate CD8^+^ T cells is a bottleneck for personalized cancer vaccine development. Computational approaches treat crucial steps from antigen processing to T cell recognition largely as separate tasks, each addressed by task-specific algorithms, with limited sharing of learned representations that can be utilized to address these tasks jointly. Here, we introduce `iPepFound`, a peptide foundation model pretrained on 233 million human and foreign (mostly viral) 8–14-residue peptides in a self-supervised manner. We transfer `iPepFound` to six prediction tasks along the MHC class I antigen presentation and T cell recognition pathway: proteasomal cleavage, transport by the transporter associated with antigen processing (TAP), peptide-MHC (pMHC) binding, pMHC stability, antigen presentation, and immunogenicity. Our immunogenicity predictor, `iPepFoundIMM`, learns relationships among pMHC residue triads through triangular multiplicative updates. Across 13 benchmarks, the transferred predictors match or outperform domain-specific models. Across 96 cancer patients, ranking neoantigens without patient-specific training places at least one validated neoantigen in the top-20 shortlist for 20% more patients than NetMHCpan-4.0, an established antigen presentation predictor whose scores were deposited with the cohort. Recurrent cancer driver mutations such as KRAS G12D rank among the top three candidates in patients carrying these mutations.

---

Immune surveillance of intracellular pathogens and tumor cells relies on major histocompatibility complex class I (MHC-I) antigen presentation and subsequent recognition by CD8^+^ T cells. Before reaching the cell surface for presentation, intracellular proteins are degraded into peptides, primarily by the proteasome, and transported into the endoplasmic reticulum by the transporter associated with antigen processing (TAP). There, peptides bind compatible human leukocyte antigen (HLA) molecules, the human form of MHC, to form peptide-MHC (pMHC) complexes. Sufficiently stable complexes reach the cell surface, where they can be recognized by CD8^+^ T cells^1,2,3^. Predicting which peptides are processed, presented, and recognized underpins epitope selection for vaccines^4^, the interpretation of immunotherapy responses^5,6^, and the design of personalized cancer vaccines^7^. Accurate prediction of immunogenicity, the likelihood of a T cell response to a peptide presented by an MHC molecule, is particularly important for personalized cancer vaccination. A patient’s tumor may harbor thousands of mutation-derived candidates, but only a limited number can be selected for manufacturing and administration^8,9,10^.

Despite its high translational value, computational prediction of immunogenicity faces two challenges. The first is the vast peptide space combined with the selectivity of antigen processing and immune recognition. Enumerating all overlapping 8–14-residue peptides from the human proteome yields on the order of 10^8^ candidates. Only a small fraction of these peptides survive antigen processing, transport, and MHC binding to reach the cell surface, and fewer still elicit a T cell response^11,12^. The second is extensive MHC polymorphism combined with sparse and biased experimental data. Tens of thousands of HLA class I alleles are known, but measurements are concentrated on a few hundred. Although immunopeptidomics has identified millions of pMHC pairs, coverage remains dominated by well-studied alleles (e.g., HLA-A*02:01) and by 9-mer peptides (peptides of nine residues)^13,14,15^. Labels for immunogenicity are scarcer still. Only tens of thousands of peptides have been directly tested for T cell response with the corresponding HLA type identified^16,17^.

Existing computational approaches address HLA allele polymorphism and data scarcity through allele representation, additional training signals, and transfer learning. NetMHCpan established the widely used strategy of representing each allele by a peptide-binding groove pseudo-sequence, enabling a single neural network to generalize to unseen alleles^18,19^. Subsequent methods expanded the available training data or jointly trained a model on related prediction tasks. HLApollo^20^ assigned peptides from multi-allelic samples to their most likely presenting HLA alleles, making these immunopeptidomes available for model training. More recently, UniPMT^21^ and UnifyImmun^22^ coupled pMHC and TCR-pMHC binding prediction through co-learning, although neither directly addressed immunogenicity. Transfer learning offers another route. For example, BigMHC^23^ transfers a presentation model to immunogenicity prediction, whereas MUNIS^24^ represents peptides and alleles using ESM-2^25^, a protein language model trained on 65 million full-length proteins. Specialist models also target individual stages of the pathway, including cleavage^26,27,28,29,30^, transport^31^, binding^32,33,34,35,36^, stability^37,38,39^, presentation^40,41,20^, and immunogenicity^41,20,42,43^. Despite these advances, to our knowledge, no prior work has developed a large-scale representation model specifically for short peptides in the context of immune recognition and applied it across the MHC-I pathway.

In recent years, protein language models (PLMs) have shown that pretraining on unlabeled protein sequences can yield representations that transfer effectively to tasks with limited labeled data^25,44,45^. Short peptides, however, differ from full-length proteins in their roles in immune surveillance. Their processing and recognition depend on the local sequence context in the source proteins and their self–foreign origin. They lack stable folds in isolation, and their interactions with MHC-I molecules depend strongly on local sequence motifs. These differences motivate pretraining tailored to short peptides. Human and viral proteomes, major sources of antigens recognized by CD8^+^ T cells, provide a peptide space orders of magnitude larger than the existing labeled datasets for the MHC-I pathway. Because peptide sequence contributes to every stage of this pathway, we hypothesized that representations learned through large-scale pretraining on proteome-derived peptides could support predictions across its stages.

Here, we introduce `iPepFound`, a Transformer-based foundation model pretrained on approximately 233 million human and foreign (mostly viral) peptides of 8–14 residues. `iPepFound` is trained with a multi-task learning strategy that jointly optimizes (1) masked-residue prediction, (2) reconstruction of the five source-protein residues flanking each end of a peptide, and (3) discrimination of peptide origin as human or foreign. The resulting representations are transferred to six tasks spanning the MHC-I antigen presentation and T cell recognition pathway: proteasomal cleavage, transport by TAP, pMHC binding, pMHC stability, antigen presentation, and immunogenicity. For downstream training, cascade transfer initializes a task model with compatible parameters from a model trained on a biologically upstream task, or on a task with abundant training data. For immunogenicity prediction, we further introduce `iPepFoundIMM`, which models relationships among triads of peptide and HLA residues through triangular multiplicative updates. We then develop Triangular Relational Inference (TRI) to interpret these learned relationships by identifying residue-triad contributions to the model’s triangular updates at inference time.

We show that the learned representations encode rich immunological and structural information. Linear probes recover four pathway properties and HLA supertypes more accurately from `iPepFound` than from general PLMs. Across 13 benchmarks spanning the six stages, the transferred models match or exceed established methods. In particular, `iPepFoundIMM` achieves the highest area under the precision-recall curve (AUPRC) on both microbial and neoepitope collections, outperforming eight previous predictors. TRI analysis of a recurrent KRAS G12D neoepitope highlights learned residue relationships associated with antigen presentation and T cell recognition. To assess whether these gains improve candidate selection under the limited capacity of personalized vaccines, we retrospectively analyzed 96 cancer patients whose mutations had been experimentally screened for T cell recognition. Our method ranks a validated neoantigen within the top-20 shortlist for 20% more patients than NetMHCpan-4.0, whose scores were deposited with the cohort (78 versus 65 patients). These gains are concentrated among peptides of lengths other than nine residues and HLA-C-restricted targets, suggesting the potential for broader population coverage. Together, these results demonstrate that pretraining on short peptides can yield representations that support predictions across the MHC-I pathway and improve neoantigen prioritization.

## Results

**iPepFound is a foundation model of short peptides** `iPepFound` is pretrained on protein fragments of 8–14 amino acids and serves as a shared representation model for six tasks spanning the MHC I antigen presentation and T cell recognition pathway (**Fig. 1a**). Each task model is trained using its own dataset, label, loss, and prediction head, with peptide representations drawn from the Transformer layer selected for that task.

**Figure 1:**
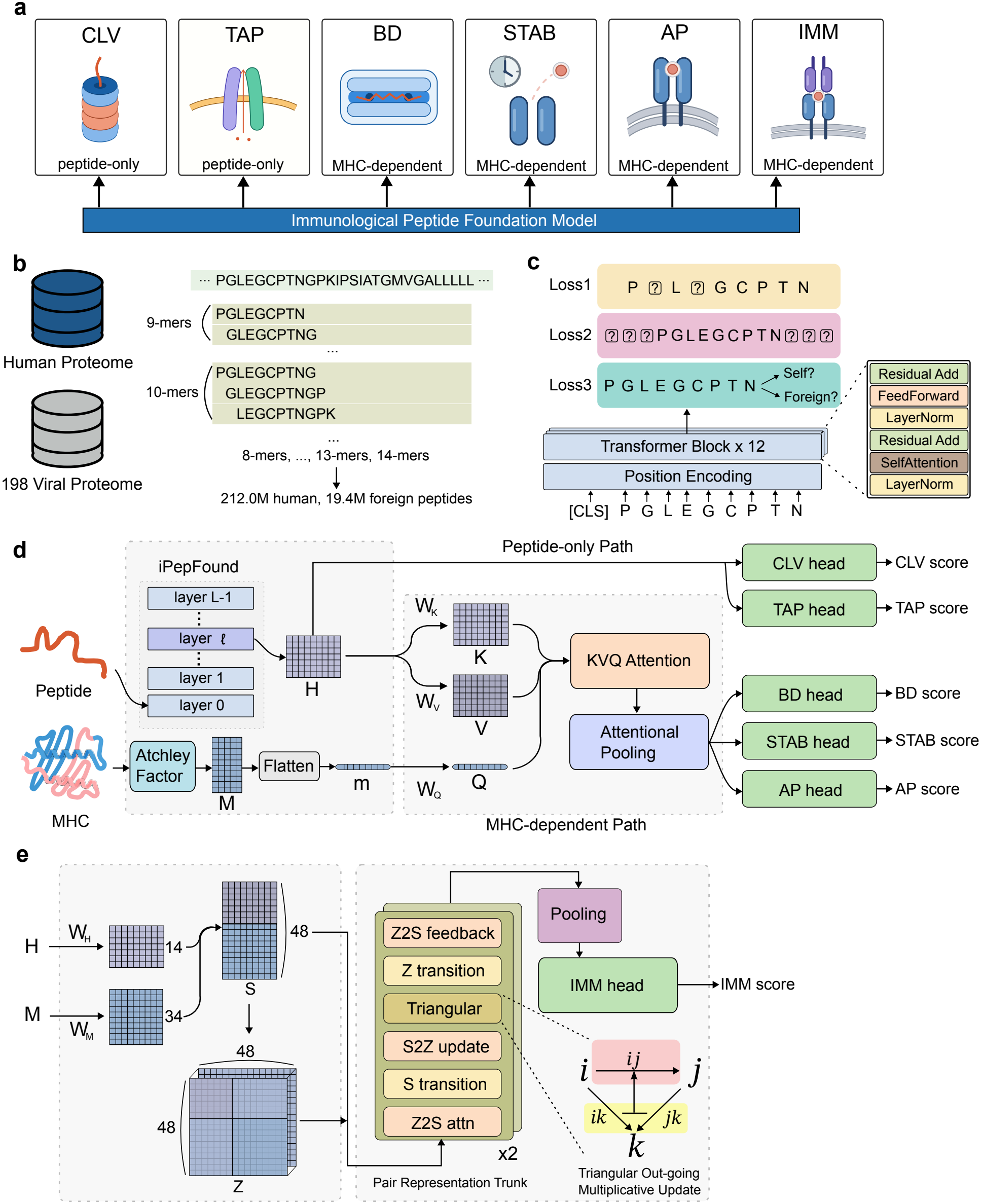
A shared peptide representation model serves six predictive tasks in the antigen presentation pathway. **(a)** Conceptual diagram of an immunological peptide foundation model (iPepFound) and the supported downstream tasks. The tasks are proteasomal C-terminal cleavage (CLV), TAP transport (TAP), peptide–MHC binding (BD), pMHC stability (STAB), antigen presentation (AP), and immunogenicity (IMM). **(b)** The pretraining corpus construction. Overlapping 8–14-mers are extracted with metadata from the human proteome (212.0 million) and 198 viral proteomes (19.4 million), and supplemented with 2.0 million IEDB peptide sequences absent from the proteome-derived set. **(c)** The architecture of iPepFound. The 12-layer Transformer is trained by jointly optimizing masked-residue prediction (Loss 1), context-residue reconstruction (Loss 2), and origin discrimination (Loss 3). **(d)** Minimal downstream architecture on top of iPepFound. For MHC-dependent tasks, the MHC pseudo-sequence is embedded into **M** using Atchley factors, and flattened into **m**. A query **Q**, derived from **m**, attends to peptide keys **K** and values **V**. Peptide-only tasks use the peptide representation **H** directly. For TAP, gradient boosting on embedding-layer features replaces the learned head (**Methods**). Here, **W**_**Q**_, **W**_**K**_, and **W**_**V**_ are the three projection matrices. Each task is trained separately. **(e)** The iPepFoundIMM architecture for immunogenicity prediction. The peptide and MHC representations **H** and **M** are used to construct the token and pair representations **S** and **Z**, respectively. Here, **W**_**H**_ and **W**_**M**_ are projection matrices. The pair representation trunk is composed of two PairFormer blocks that alternate token and pair updates. In the outgoing triangular multiplicative update, the pair state for residues *i* and *j* is modulated by the third residue *k*.

Pretraining begins with a large-scale corpus of 233 million 8–14-residue peptides derived from the human proteome (212.0 million) and 198 viral proteomes (19.4 million), supplemented with 2.0 million peptide sequences from IEDB that are absent from the proteome-derived set (**Fig. 1b, Methods**; **Supplementary Table S1**). Human-derived peptides are labeled as human and all others as foreign, and each proteome-derived peptide is further annotated with its source protein and the five residues flanking each end. This corpus is approximately 400 *×* larger than the set of labeled positives for antigen presentation (AP) and 150,000 *×* larger than that for immunogenicity (IMM). Peptides are tokenized using a vocabulary of 20 standard amino acids and five special tokens (**Methods**). Learned token and positional embeddings are summed and passed through 12 Transformer blocks to produce contextual representations. Pretraining jointly optimizes three objectives (**Fig. 1c**): masked-residue prediction, which recovers randomly masked residues within a peptide, context-residue reconstruction, which predicts the five residues flanking each end from the peptide alone, and origin discrimination, which distinguishes human from foreign (mostly viral) peptides. Together, these objectives capture intrinsic peptide sequence patterns, source-protein context, and self–foreign differences.

Five of the six pathway tasks use compact predictors built on peptide representations learned by `iPepFound` (**Fig. 1d**). Proteasomal cleavage (CLV) and TAP use peptide representations alone, whereas pMHC binding (BD), pMHC stability (STAB), and antigen presentation (AP) additionally condition on 34 polymorphic HLA groove residues using attention pooling (**Methods**). Lightweight prediction heads map these pooled representations to task-specific outputs, except for TAP, where the small dataset favored gradient boosting on embedding-layer representations. We kept these predictors simple to demonstrate the value of the pretrained representation model. For each task, validation performance determined which Transformer layer supplied the representations and whether training was initialized from an upstream task checkpoint.

For immunogenicity prediction, we developed `iPepFoundIMM` to model relationships among peptide and HLA residues (**Methods**). Even in a short bound peptide, a single substitution can alter TCR-facing geometry at distal positions^46,47^. Inspired by pair representation in protein folding models, `iPepFoundIMM` jointly refines residue and directed residue-pair representations through two PairFormer blocks^48,25,49^. Each pair representation is updated using information from other peptide or HLA groove residues before pooling (**Fig. 1e**). To address the scarcity of immunogenicity labels, we pretrained the pair representation trunk sequentially on 450,000 AP examples and 450,000 BD examples, reinitializing only the task-specific classifiers between stages. During immunogenicity training, we froze the pretrained trunk and trained only the classifier, preserving the learned peptide-MHC representations rather than estimating them anew from limited T cell activation data. The `iPepFound` encoder remains frozen throughout.

`iPepFound` **encodes rich immunological properties of peptides** To assess the effect of model scale, we trained four models with 5M, 22M, 150M, and 513M parameters. All three pretraining losses decreased with increasing model capacity (**Fig. 2a**).

**Figure 2.**
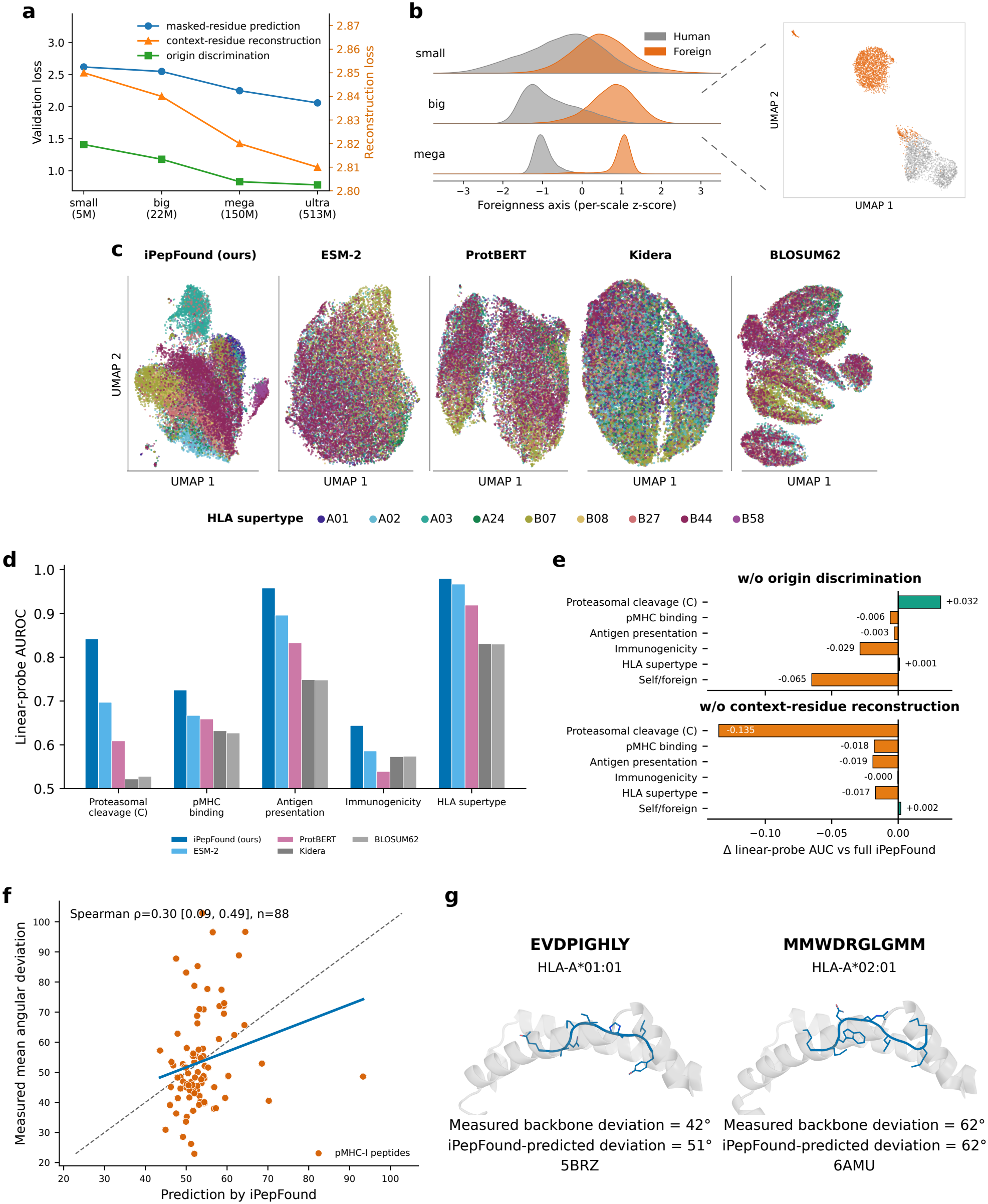
iPepFound representations of short peptides encode their immunological and structural properties. **(a)** Validation loss for each of the three pretraining objectives across the small (5M), big (22M), mega (150M), and ultra (513M) models. Masked-residue prediction and origin discrimination are plotted against the left axis. Context-residue reconstruction (orange) is plotted against the right axis. **(b)** Kernel density estimates of the standardized 1D linear-discriminant projections of final-layer [CLS] representations for human (gray) and foreign (orange) peptides from models with 5M, 22M, and 150M parameters. Higher scores indicate foreign origin (**Methods**). Right, UMAP visualization of 2,000 randomly sampled human and 2,000 foreign peptides represented by the 150M model. **(c)** UMAP visualizations of 20,000 HLA Ligand Atlas peptides represented using frozen `iPepFound` final-layer [CLS] states, mean-pooled final-layer ESM-2 states, mean-pooled final-layer ProtBERT states, sequence-averaged canonical Kidera factors^96^, and sequence-averaged BLOSUM62 rows. Points are colored by their assigned HLA supertype. **(d)** AUROC of linear probes trained on frozen `iPepFound` final-layer [CLS] representations and the baseline representations shown in **(c)** to predict C-terminal cleavage, antigen presentation, pMHC binding, immunogenicity, and HLA supertype. Each task uses its own benchmark dataset (**Methods**). HLA-supertype prediction uses all 57,698 peptides from the HLA Ligand Atlas. HLA-supertype performance is the macro-AUROC, calculated as the unweighted average of the nine one-versus-rest AUROCs. **(e)** Difference in frozen linear-probe AUROC relative to the matched full 5M `iPepFound` model after ablating either origin discrimination or context-residue reconstruction. Negative (leftward) values indicate reduced probe performance. **(f)** Leave-one-peptide-out ridge-regression predictions of mean backbone angular deviation from the empirical extended reference (**Methods**) (*x*-axis) versus values measured from the 126 deposited non-redundant pMHC-I crystal structures (*y*-axis) curated for TCRen^50^, averaged over the structures of each of the 88 unique peptides. Spearman *ρ* = 0.30 (95% bootstrap confidence interval, 0.09–0.49; *n* = 88). **(g)** Contrasting pMHC-I examples: EVDPIGHLY–HLA-A*01:01 (PDB 5BRZ; measured/predicted mean angular deviation, 42^*°*^*/*51^*°*^) and MMWDRGLGMM–HLA-A*02:01 (PDB 6AMU; 62^*°*^*/*62^*°*^).

We visualized sampled peptide representations from the final Transformer block using uniform manifold approximation and projection (UMAP), colored by human or foreign origin (**Methods, Details on the immunological property probing of** `iPepFound`). Human and foreign peptides separated more clearly as model scale increased. A linear discriminant classifier using representations from the 150M-parameter model achieved an area under the receiver operating characteristic curve (AUROC) of 0.995 (**Fig. 2b, Supplementary Fig. S1a**). Using the distance to the nearest human peptide in embedding space (NN-to-self), `iPepFound` distinguished human from foreign peptides with an AUROC of 0.950, whereas ESM-2^25^-based distances were barely above chance with an AUROC of 0.528 (**Supplementary Fig. S1b**).

Peptide embeddings in the UMAP formed local neighborhoods concordant with cognate HLA supertypes, with a 15-nearest-neighbor purity of 0.506, compared with 0.352 for ESM-2 (**Fig. 2c, Supplementary Fig. S1c**). Although the peptides did not form clearly separated clusters, this greater local concordance suggests that `iPepFound` representations better capture HLA-binding preferences. The learned self-foreign axis, defined by a linear discriminant classifier, also placed autoimmune epitopes closer to the foreign pole than to typical self-peptides, despite their human origin and the absence of autoimmune labels during pretraining. We examined 369 experimentally identified MHC-I-restricted autoimmune T cell epitopes from IEDB^17^. Relative to length- and composition-matched human peptides, these epitopes showed a displacement of 1.284 control standard deviations toward the foreign pole (95% confidence interval 1.055–1.528), a larger shift than observed with the baseline representations (**Supplementary Fig. S2a**). This shift remained significant relative to a more stringent control set of 826 human-source, MHC-I-restricted peptides with positive T cell assays from donors annotated as healthy^17^ (AUROC of 0.609, two-sided Mann–Whitney *U*-test, *p* = 1.8 *×*10^*−*9^) (**Supplementary Fig. S2b**). Displacement was toward the foreign pole in all seven autoimmune diseases represented by at least ten peptides (**Supplementary Fig. S2c,d**).

Using peptide representations from the frozen `iPepFound`, linear probes decoded four pathway stages and HLA supertypes more accurately than probes trained on general PLMs or model-free encodings. Compared with ESM-2, the strongest baseline, `iPepFound` increased AUROC from 0.697 to 0.842 for C-terminal cleavage, from 0.896 to 0.958 for antigen presentation, and from 0.586 to 0.644 for immunogenicity (**Fig. 2d**). These gains reflect information accessible to linear probes without downstream fine-tuning. To assess the contributions of the pretraining objectives, we performed ablations using the 5M-parameter models (**Fig. 2e**). Removing the context-residue reconstruction loss reduced C-terminal cleavage AUROC by 0.135, with smaller reductions for antigen presentation and binding. Removing the origin discrimination loss reduced AUROC by 0.065 for self-versus-foreign decoding and by 0.029 for immunogenicity prediction. These results demonstrate the effectiveness of domain-specific pretraining objectives in learning immunologically relevant representations of short peptides.

Peptide representations from the frozen `iPepFound` also encode conformational information, despite pretraining without atomic coordinates or structural supervision. Across 126 MHC-I–peptide crystal structures of 88 unique peptides curated by TCRen^50^ from the Protein Data Bank^51^, ridge regression with leave-one-peptide-out cross-validation predicted each peptide’s mean backbone deviation from the empirical median-angle reference at Spearman *ρ* = 0.297 (95% confidence interval 0.090–0.488, **Fig. 2f, Methods**). This correlation exceeded those of all baseline representations evaluated on the same peptides: BLOSUM62 (*ρ* = 0.221), ESM-2 (*ρ* = 0.203), amino-acid composition (*ρ* = 0.188), Atchley factors (*ρ* = 0.028), and ProtBERT (*ρ* = 0.010) (**Supplementary Fig. S3a**). Two examples illustrate the predicted differences in backbone deviation (**Fig. 2g**). The more extended peptide `EVDPIGHLY`, bound to HLA-A*01:01 (PDB 5BRZ), had a measured deviation of 42^*°*^ and a predicted deviation of 51^*°*^, whereas the centrally bulged peptide `MMWDRGLGMM`, bound to HLA-A*02:01 (PDB 6AMU), had measured and predicted deviations of 62^*°*^. For 8-14-mer human peptide sequences with predicted structures in the AlphaFold database^52^ (**Methods**), under protein-grouped cross-validation, `iPepFound` achieved AUROCs of 0.807 and 0.750 for predicting three-state (helix, strand, and coil) and eight-state Dictionary of Secondary Structure of Proteins (DSSP) labels, respectively. These scores were slightly below those of ESM-2 650M (0.817 and 0.764), which was trained on full-length proteins and thus had access to long-range context relevant to secondary structure (**Supplementary Fig. S3b**).

`iPepFound` **matches or exceeds specialist methods across pathway tasks** We next developed task-specific predictors based on `iPepFound`, named by appending the corresponding task abbreviation: iPepFoundCLV, iPepFoundTAP, iPepFoundBD, iPepFoundSTAB, iPepFoundAP, and `iPepFoundIMM`. Following prior work, we evaluated CLV using AUROC^30^; BD, AP, and IMM using the area under the precision-recall curve (AUPRC)^34,20,23^; TAP using the Pearson correlation coefficient^31^; and STAB using the Spearman correlation coefficient^39^. Details of task-specific fine-tuning are described in **Methods**. Across the four tasks with established Net-family predictors, the corresponding `iPepFound` predictor performed better in all cases, with gains of 0.069 AUROC for CLV, 0.061 AUPRC for BD, 0.191 Spearman *ρ* for STAB, and 0.057 AUPRC for AP. The Net family lacks dedicated predictors for the remaining two tasks. For IMM, `iPepFoundIMM` outperformed NetMHCpan-4.1, used as a presentation-based comparator, by 0.055 in AUPRC. For TAP, iPepFoundTAP outperformed DeepTAP^31^ by 0.017 Pearson *r* (**Fig. 3a**). Summary statistics for the training and validation data of each task are presented in **Supplementary Table S2**, and those for the test data are presented in **Supplementary Table S3**.

**Figure 3:**
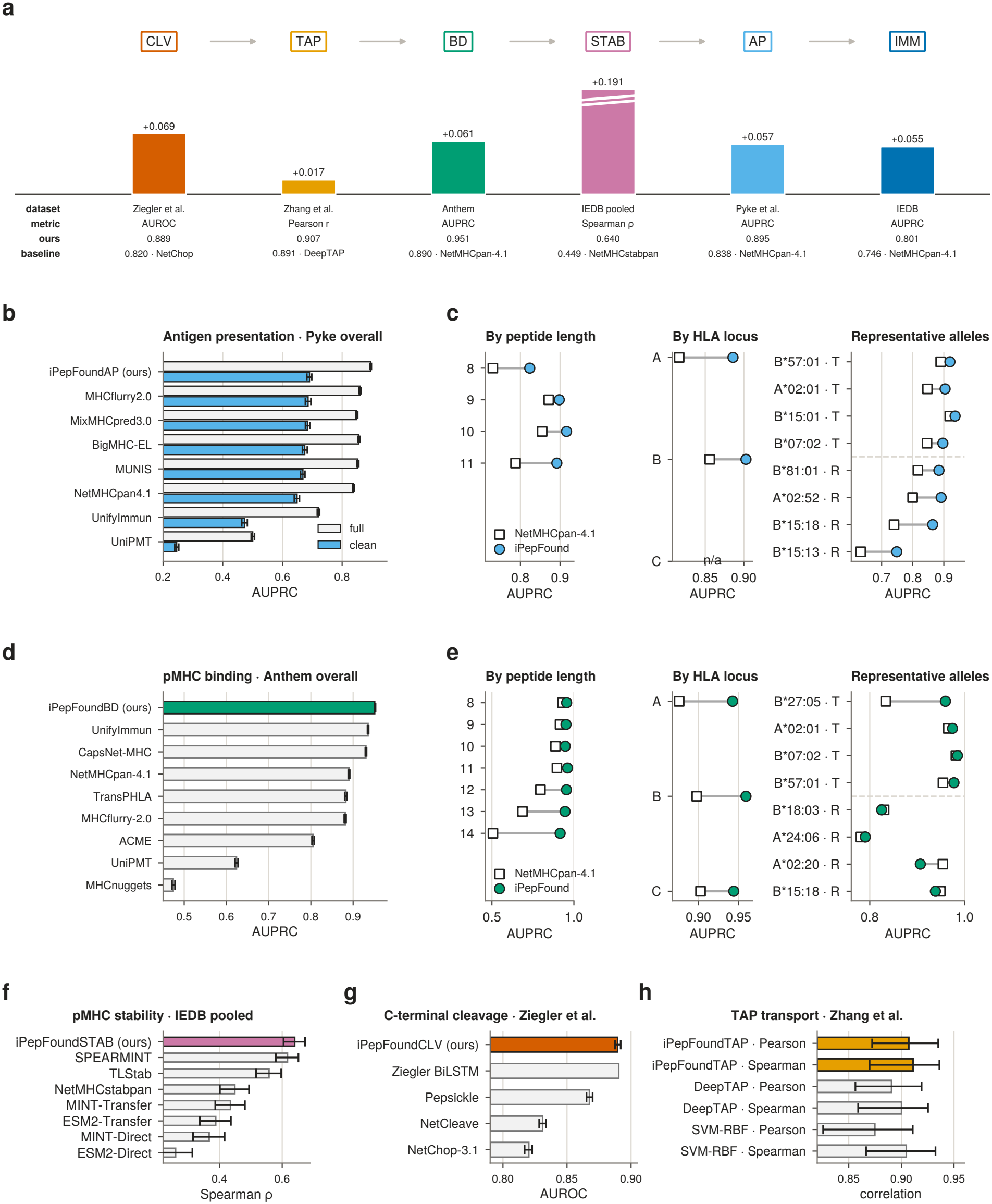
A shared peptide encoder matches or exceeds specialist methods across the MHC-I antigen presentation pathway. **(a)** Performance of predictors adapted from `iPepFound` across six pathway tasks, including C-terminal cleavage (CLV), TAP transport, pMHC binding (BD), pMHC stability (STAB), antigen presentation (AP), and immunogenicity (IMM). Bars show gains over the corresponding Net-family baseline, with DeepTAP used for TAP and NetMHCpan-4.1 used as a presentation-based comparator for IMM, using each benchmark’s evaluation metric. The table beneath the bars lists each dataset, metric, and full score for both methods. The STAB bar is truncated because its gain of 0.191 points exceeds the plotted range. **(b)** Antigen presentation AUPRC on the full Pyke set (*n* = 802,893) and on the overlap-free subset whose peptide-allele pairs are absent from the iPepFoundAP training set (*n* = 776,754), comparing iPepFoundAP with seven baseline methods. The filtered subset retains 13,013 of 38,233 positives (more than 96% of removed pairs are positives), so AUPRC values are not comparable between the two datasets. **(c)** Matched iPepFoundAP and NetMHCpan-4.1 AUPRC on the full Pyke set by peptide length, HLA locus, and representative allele. Pyke contains no HLA-C examples, so the locus breakdown covers HLA-A and HLA-B only. **(d)** AUPRC for pMHC-binding prediction by iPepFoundBD and eight baseline methods on the Anthem test split (*n* = 509,634; **Supplementary Table** S3, **Methods**). **(e)** AUPRC for pMHC binding prediction by iPepFoundBD and NetMHCpan-4.1 on the Anthem test split, stratified by peptide length, HLA locus, and representative allele. In **(c**,**e)**, T (typical) and R (rare) denote four alleles with the highest and four with the lowest frequencies in the training data, respectively, each with at least 50 positive and 50 negative evaluation examples. **(f)** Spearman correlation for pMHC stability prediction by iPepFoundSTAB and seven baseline methods on 1,133 pooled IEDB measurements. **(g)** AUROC for C-terminal cleavage prediction by iPepFoundCLV, Ziegler BiLSTM, Pepsickle, NetCleave, and NetChop-3.1 on the Ziegler et al. dataset (*n* = 113,122). **(h)** Pearson and Spearman correlations for TAP transport prediction by iPepFoundTAP, DeepTAP, and an SVM-RBF on the same Zhang et al. DS613 test set (*n* = 123). Error bars indicate 95% confidence intervals calculated using percentile bootstrap in **(b**,**d**,**g)** and for iPepFoundTAP and DeepTAP in **(h)**, and approximate Fisher’s-*z* intervals in **(f)** and for SVM-RBF in **(h)**. Additional binding, controlled-presentation, and assay-stratified stability results are shown in **Supplementary Fig. S4**.

On the complete Pyke benchmark^53^, iPepFoundAP achieved an AUPRC of 0.895, outperforming MHCflurry-2.0^33^, MixMHCpred3.0^40^, BigMHC-EL^23^, MUNIS^24^, and NetMHCpan-4.1^19^ (**Fig. 3b**). However, the training datasets used by these models, including our own, overlap with the Pyke benchmark. To control for this leakage, we re-evaluated all methods on the clean subset of Pyke containing peptide–HLA pairs absent from our training set (776,754 of 802,893 examples). This provides a conservative comparison for `iPepFound`, as potential overlap with some baseline methods’ training data still remains. This filtering reduced the positive rate from 4.76% to 1.68%, and all methods showed lower AUPRCs. Nevertheless, the ranking was largely unchanged: iPepFoundAP remained the best-performing method, with an AUPRC of 0.691, followed by MHCflurry-2.0 (0.686); NetMHCpan-4.1 achieved an AUPRC of 0.649 (**Fig. 3b**). We also trained and evaluated iPepFoundAP using the exact training, validation, and test splits of BigMHC and MUNIS. On these respective splits, iPepFoundAP achieved AUPRCs of 0.887 and 0.953, compared with 0.854 for BigMHC-EL and 0.951 for MUNIS (**Supplementary Fig. S4a,b**). `iPepFound`AP also outperformed NetMHCpan-4.1 in every peptide-length stratum from 8 to 11 residues and across representative alleles with high and low frequencies in the training data (**Fig. 3c**). The largest gains were observed for low-frequency alleles B*15:13 (AUPRC 0.749 vs. 0.633), B*15:18 (0.864 vs. 0.740), A*02:52 (0.891 vs. 0.800), and B*81:01 (0.884 vs. 0.816).

For peptide–MHC binding, iPepFoundBD achieved an AUPRC of 0.951 on Anthem, outperforming UnifyImmun^22^ (0.935), CapsNet-MHC^32^ (0.930), and UniPMT^21^ (0.624) (**Fig. 3d**). On the HPV-focused Bonsack dataset, iPepFoundBD achieved an AUPRC of 0.682, exceeding the strongest baseline, ACME^34^ (0.645) (**Supplementary Fig. S4c**). iPepFoundBD also outperformed the binding-affinity predictions of NetMHCpan-4.1 in every peptide-length stratum from 8 to 14 residues and across representative alleles (**Fig. 3e**). These specialist methods use diverse architectures and training strategies. CapsNet-MHC employs a capsule network, whereas ACME combines convolutional and attention modules. UniPMT^21^ and UnifyImmun^22^ incorporate TCR–pMHC binding data, using a graph convolutional network and a two-phase training strategy, respectively. The iPepFoundBD prediction head uses a simpler design based on HLA-conditioned attention pooling of peptide representations. These results suggest that pretraining on hundreds of millions of short peptides can support strong binding prediction even with a lightweight prediction head.

For peptide–MHC stability prediction, iPepFoundSTAB was initialized from iPepFoundBD and fine-tuned on stability data, given the limited training data for this task (**Methods**). It achieved the highest Spearman correlation on the IEDB holdout (*ρ* = 0.640, compared with 0.617 for SPEARMINT^39^; **Fig. 3f** ). Across the three assay subsets comprising this dataset, iPepFoundSTAB ranked first on the cellular subset (*ρ* = 0.297, compared with 0.273 for NetMHCstabpan and 0.220 for SPEARMINT), and second on the purified and SPA subsets, where SPEARMINT and TLStab ranked first, respectively (**Supplementary Fig. S4d–f** ). Correlations were low for all methods on the cellular subset, for which stability training data were particularly scarce (*n* = 105). SPEARMINT builds on MINT^54^, an ESM-2 650M variant with dual intra- and cross-chain attention pretrained on approximately 96 million protein–protein interactions. iPepFoundSTAB achieved performance comparable to these specialist methods using our 150M-parameter peptide representation model, the 34-residue HLA pseudo-sequence, and a lightweight prediction head.

For C-terminal cleavage prediction, iPepFoundCLV achieved an AUROC of 0.889 on the Ziegler dataset^30^, with no statistically significant difference from Ziegler-BiLSTM retrained under leakage controls (AUROC of 0.890; two-sided bootstrap test, *p* = 0.44, 2,000 resamples), and outperformed the other pretrained supervised cleavage predictors (**Fig.3g**). Ziegler-BiLSTM underwent extensive hyperparameter optimization using Optuna^55^, whereas iPepFoundCLV retained our lightweight prediction head. For TAP transport, iPepFoundTAP used position-specific features from the `iPepFound` embedding layer and achieved a Pearson *r* of 0.907 and a Spearman *ρ* of 0.911 on the DeepTAP DS613 dataset, compared with 0.891 and 0.900 for DeepTAP, respectively (**Fig. 3h**).

Complementary metrics further clarified the performance of iPepFoundAP and iPepFoundBD. On Pyke, iPepFoundAP outperformed NetMHCpan-4.1 in AUPRC, AUROC, and PPV@*N*_+_, defined as the precision among the top *N*_+_ predictions, where *N*_+_ is the number of positive examples in the benchmark (**Supplementary Fig. S4g**). On Anthem, iPepFoundBD likewise outperformed NetMHCpan-4.1 in all three metrics (**Supplementary Fig. S4h**).

`iPepFoundIMM` **improves activation-defined immunogenicity prediction** Labeled data for immunogenicity prediction are scarce, with 6,632 peptide–HLA pairs in the training and validation sets, including 1,538 positives. Because positives are rarer still in practical applications, we used AUPRC as the primary evaluation metric to assess precision and recall under class imbalance. `iPepFoundIMM` achieved the highest AUPRC among all methods evaluated on the IEDB microbial collection (0.801), ahead of PRIME-2.0 (0.789) and BigMHC-IM (0.787) (**Fig. 4a**). For neoepitope evaluation, we used the BigMHC neoepitope set, which combines 923 peptide–HLA pairs from TESLA^11^, NEPdb^56^, Neopepsee^57^, and MANAFEST^58^. We separately evaluated the MANAFEST subset of 824 examples, which the BigMHC investigators generated with the MANAFEST assay by measuring antigen-specific T cell clonotype expansion in 16 patients with non-small-cell lung cancer (NSCLC). No MANAFEST data were used to train `iPepFoundIMM`. `iPepFoundIMM` achieved AUPRCs of 0.365 on the BigMHC neoepitope set and 0.348 on MANAFEST, compared with 0.319 and 0.308, respectively, for BigMHC-IM (**Fig. 4b,c**).

**Figure 4:**
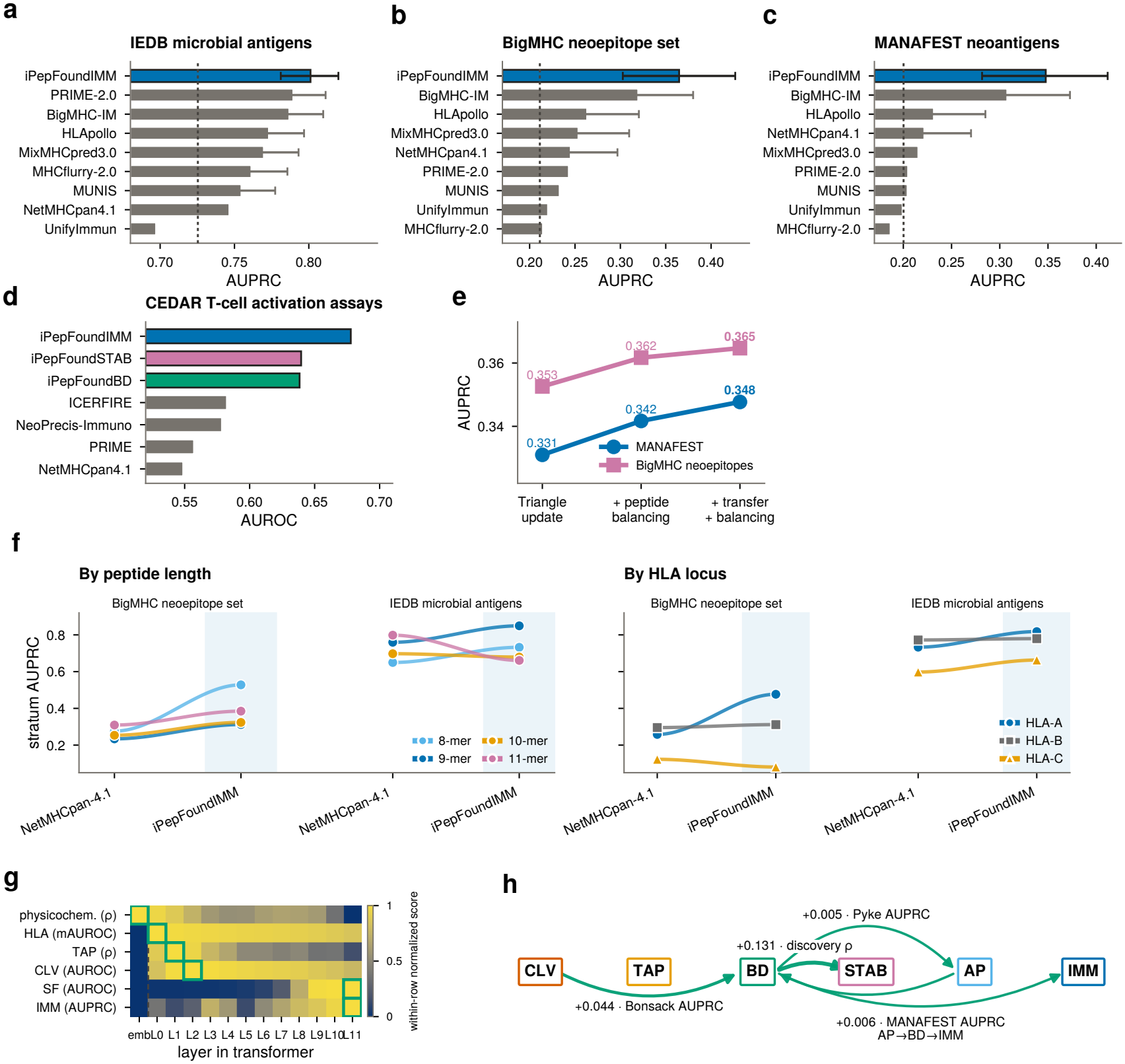
iPepFoundIMM improves immunogenicity prediction across microbial antigens and cancer neoepitopes. **(a–c)** AUPRC for immunogenicity prediction by `iPepFoundIMM`, BigMHC-IM, HLApollo, PRIME-2.0, MixMHCpred-3.0, NetMHCpan-4.1, MHCflurry-2.0, MUNIS and UnifyImmun on **(a)** the IEDB-derived HLApollo BM8 microbial-antigen set^20^ (*n* = 2,345, 1,701 immunogenic), **(b)** the BigMHC neoepitope set (*n* = 923, 195 immunogenic) and **(c)** MANAFEST, which assesses the T cell clonotype expansion in 16 patients with NSCLC (*n* = 824, 165 immunogenic). Vertical reference lines indicate the random-prediction AUPRC baseline. Capped error bars indicate 95% peptide-bootstrap confidence intervals. **(d)** AUROC on 450 functional-assay examples from the NeoPrecis CEDAR MHC I test set (181 immunogenic), using the same metric as the original study^42^. `iPepFoundBD` and `iPepFoundSTAB` are shown for reference and received no immunogenicity supervision. **(e)** Mean AUPRC across three seeds for `iPepFoundIMM` on MANAFEST and the BigMHC neoepitope set. The *x*-axis adds peptide group balancing, which gives equal total loss weight to mutated-self and remaining peptides, followed by sequential AP-to-BD-to-IMM transfer. **(f)** AUPRC for `iPepFoundIMM` and NetMHCpan-4.1, stratified by peptide length and HLA locus, on the IEDB microbial and BigMHC neoepitope sets shown in **(a**,**b). (g)** Linear-probe performance on frozen representations from the embedding layer and 12 Transformer layers for physicochemical properties (mean residue hydropathy), HLA supertype (HLA), TAP transport (TAP), C-terminal cleavage (CLV), self–foreign origin (SF) and immunogenicity (IMM). Colors are normalized within each property. **(h)** Performance gains from transfer relative to matched controls trained with the same procedure, data, and random seed but without upstream initialization. Each gain is reported in the corresponding target task’s evaluation metric.

The NeoPrecis harmonization of CEDAR^42^ provides an MHC-I neoantigen benchmark comprising 450 functional assay examples, of which 181 (40.2%) are immunogenic. Positivity is defined by enzyme-linked immunosorbent spot (ELISPOT), bioactivity, intracellular cytokine staining, or cytotoxicity. Following the source study^42^, we evaluated performance using AUROC. `iPepFoundIMM` achieved an AUROC of 0.678, exceeding ICERFIRE, NeoPrecis-Immuno, PRIME, and NetMHCpan-4.1 (0.549–0.582; **Fig. 4d**). Both `iPepFoundBD` and `iPepFoundSTAB` also outperformed all four comparators, with AUROCs of 0.638 and 0.640, respectively, despite receiving no immunogenicity supervision.

Two training techniques further improved immunogenicity prediction (**Fig. 4e**). Mutated-self peptides, defined as peptides with a reported wild-type counterpart or, when unavailable, a single-substitution neighbor in the human proteome, comprise 71% of the training set and all examples in both neoepitope evaluation sets. Their positive rate is 9.1%, compared with 56.9% for the remaining, predominantly pathogen-derived peptides. Group balancing weights each example’s binary cross-entropy loss inversely to its group’s frequency, giving both groups equal total weight. In a matched comparison, equal weighting of the mutated-self and remaining peptide groups in the loss function increased AUPRC from 0.353 to 0.362 on the BigMHC neoepitope set and from 0.331 to 0.342 on MANAFEST. Sequential transfer through AP, BD, and IMM further increased AUPRC to 0.365 and 0.348, respectively.

Evaluation by peptide length and HLA locus identified where `iPepFoundIMM` most clearly outperformed NetMHCpan-4.1 (**Fig. 4f** ). We used NetMHCpan-4.1 for antigen presentation as a comparator because it is widely used, antigen presentation is central to immunogenicity (**Fig. 4d**), and the Net-family lacks a dedicated immunogenicity predictor. NetMHCpan-4.1 and `iPepFoundIMM` used ensembles of 50 and three models, respectively. Both the BigMHC neoepitope and IEDB microbial collections contain peptides of 8–11 residues. On the BigMHC neoepitope set, `iPepFoundIMM` achieved higher AUPRC at every length, with the largest gain for eight-residue peptides (0.528 versus 0.276). On the IEDB microbial collection, it performed better for eight- and nine-residue peptides, but not for ten- and eleven-residue peptides. By HLA locus, the largest gain in neoepitopes was observed for HLA-A (0.477 versus 0.258), whereas the two methods performed similarly for HLA-B (0.312 versus 0.296). For HLA-C, neither method performed appreciably above the random chance baseline of 0.061 (0.081 for `iPepFoundIMM` and 0.123 for NetMHCpan-4.1), based on only 14 positives among 228 peptide–HLA pairs. In the microbial collection, `iPepFoundIMM` performed better across all three loci. Of the 24 peptide-length and HLA-locus combinations across both collections, 19 contained at least five positive and five negative examples, and `iPepFoundIMM` achieved higher AUPRC in 14 of these 19 combinations.

We examined where pathway-relevant information becomes accessible across the Transformer layers of `iPepFound`, evaluating each property on its own benchmark set (**Methods**). Regularized linear probes were trained on representations from the embedding layer (emb) and each of the 12 Transformer layers (L0–L11) (**Fig. 4g**). The resulting profiles showed distinct patterns with depth. Mean residue hydropathy (Kyte-Doolittle GRAVY^59^) was almost perfectly recoverable from the mean-pooled embedding-layer representations (*ρ* = 0.999). HLA-supertype prediction peaked after the first attention block (L0), with a macro-AUROC of 0.981, whereas TAP transport and C-terminal cleavage prediction peaked at L1 and L2, respectively (Pearson *r* = 0.835 and AUROC = 0.834). The early peak for HLA supertype suggests that shallow representations capture sequence motifs associated with anchor-residue preferences. By contrast, self–foreign classification peaked at L11 (AUROC = 0.994, up from 0.689 at L0), as did immunogenicity prediction (AUPRC = 0.784, up from 0.758 and 0.749 at L0 and L1, compared with a random baseline of 0.582 on the dataset). These results suggest that information relevant to immune recognition becomes increasingly linearly accessible in the later layers.

To quantify the contribution of cascade transfer, we trained a matched control for each downstream task using the same training procedure and data, but without upstream initialization. Cascade transfer improved prediction across all four downstream tasks in which it was used (**Fig. 4h**). Initializing BD from CLV increased AUPRC by 0.044 on the Bonsack dataset. Transfer from BD improved both STAB and AP prediction, increasing Spearman correlation by 0.131 on the SPEARMINT discovery test set and AUPRC by 0.005 on the Pyke dataset, respectively. For IMM, the sequential AP-to-BD-to-IMM transfer increased AUPRC by 0.006 on MANAFEST. These improvements extended across tasks with widely differing amounts of labeled training data, ranging from 5,969 examples for IMM to 3,642,296 for AP.

`iPepFoundIMM` **highlights residues important for immune recognition** We next investigated the learned relational computation of `iPepFoundIMM` to understand how the model arrives at its immunogenicity predictions. The outgoing triangular multiplicative update aggregates messages through every valid third residue *k* to refine the directed pair state (*i, j*). Here, *k* is termed the *gate* of the triad (*i, j, k*). Triangular relational inference (TRI) decomposes this pair state update over its gates. Its contrastive form decomposes the mutant–wild-type difference in this update over those shared gates, identifying which peptide positions and HLA gates contribute most strongly to the model’s response to the mutation.

We focused on the clinically validated KRAS G12D–HLA-C*08:02 nonamer (9-mer), for which 3D structures are publicly available^60^. The wild-type (WT) peptide `GAGGVGKSA` differs from the mutant (MT) peptide `GADGVGKSA` only by a Gly-to-Asp substitution at the third peptide position (P3) (**Fig. 5a**). Experimentally, the mutant peptide is presented by HLA-C*08:02 and recognized by therapeutic T cell receptors (TCRs), whereas the matched wild-type peptide is not presented^61^. In the mutant pMHC structure, the P3 Asp carboxylate forms a 2.63-Å salt bridge with HLA Arg156 (PDB 6ULI, **Fig. 5b**), whereas wild-type P3 Gly lacks the side chain required for this interaction. `iPepFoundIMM` and iPepFoundAP assigned higher scores to the mutant, consistent with the experimental comparison (**Fig. 5c**).

**Figure 5:**
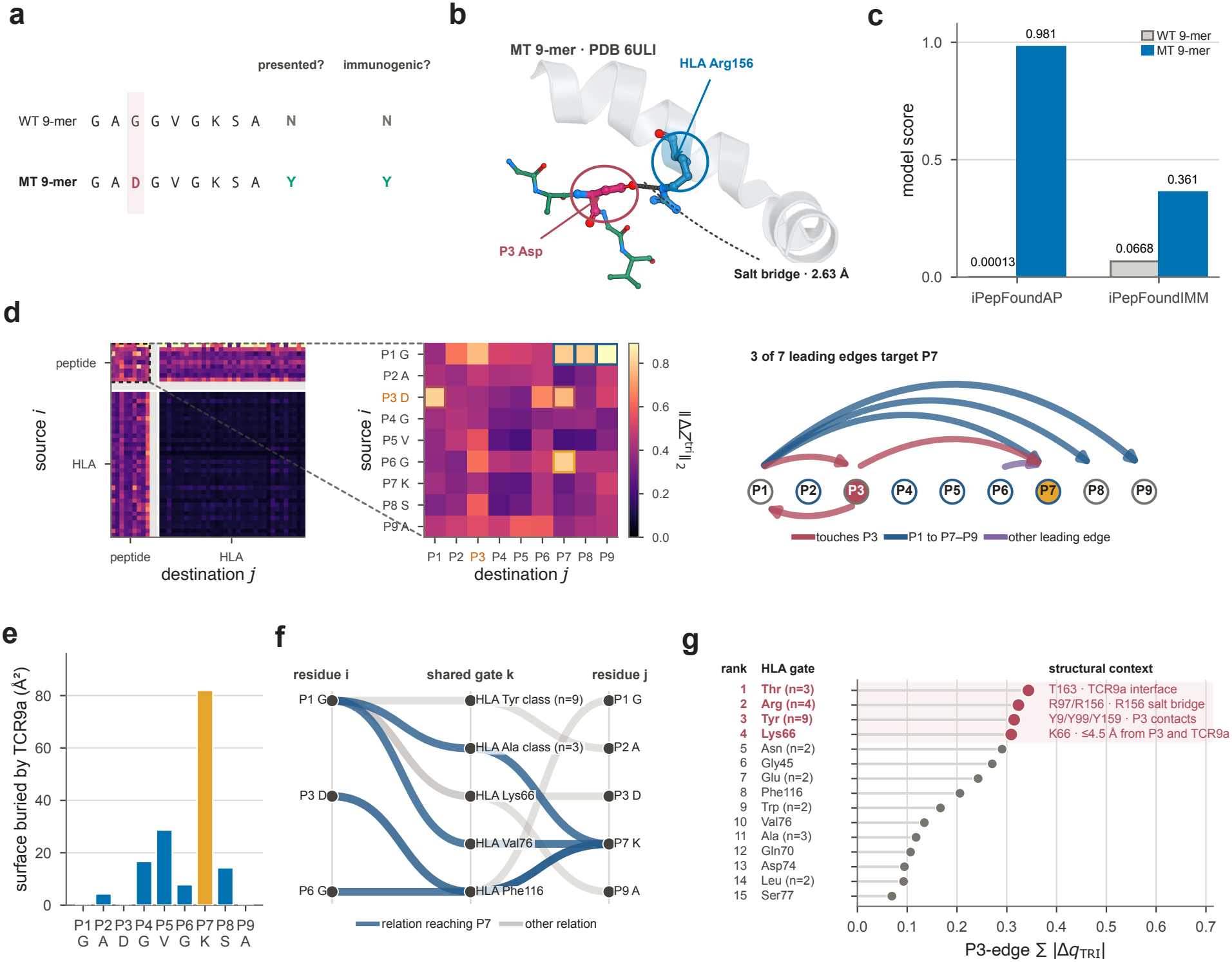
Interpreting iPepFoundIMM’s triangular updates for immunogenicity prediction. **(a)** WT (GAGGVGKSA) and MT (GADGVGKSA) differ only at P3. Y/N indicates reported HLA-C*08:02 presentation and therapeutic-TCR recognition^61^. Presentation is necessary but not sufficient for immunogenicity. **(b)** In the mutant structure (PDB 6ULI), P3 Asp forms a 2.63 Å salt bridge with HLA Arg156. WT Gly lacks the side chain required for this interaction, and no matched WT structure is available. **(c)** Bars compare WT and MT scores from iPepFoundAP (0.00013, 0.981) and `iPepFoundIMM` (0.0668, 0.361). Scores are not calibrated probabilities. **(d)** Heatmap showing MT-minus-WT triangular-update magnitudes in the second PairFormer block. A directed arc diagram highlights the seven largest peptide-only edges, three of which target P7. Arc color denotes edge class. Width scales with magnitude. All seven magnitudes are within 15% of the largest. **(e)** The TCR9a footprint on the mutant peptide peaks at P7 Lys (82.0 Å^2^ buried surface area), with no direct contact at P3. **(f)** Contrastive triangular relational inference (TRI) identifies the eight highest-scoring residue triads among 1,584 valid triads in the second PairFormer block. Blue ribbons highlight triads reaching the P7 recognition hotspot, and gray ribbons indicate the remaining triads. Overlapping ribbons appear darker (HLA Phe116*→*P7 K). **(g)** HLA gate classes ranked by summed absolute contrastive TRI relevance, ∑|Δ*q*_TRI_|, over P3-containing edges. Each HLA gate label gives the number of groove residues sharing that amino-acid identity. Red highlights the four leading gate classes and their structural context. TRI describes model computations, not contacts, energies, or causal residue relays.

We compared the triangle-output tensors from the final PairFormer block (block-2) between mutant and wild-type nonamers paired with the same HLA allele. A trivial response would be localized at the point of mutation, P3. However, the 48 *×* 48 (14 peptide residues plus the 34 HLA pseudo-sequence residues) difference spanned peptide–peptide, peptide– HLA, HLA–peptide, and HLA–HLA sectors (**Fig. 5d**). Within the P1–P9 peptide sector, three of the seven leading directed edges targeted P7: P6*→* P7, P1 *→*P7, and P3*→* P7. The remaining four leading edges were P1*→* P9, P3*→*P1, P1*→* P8, and P1*→* P3. Thus, the mutation response is distributed rather than localized at the substituted position, with P7 acting as the most frequent target among these edges and P1 as the most frequent source. The mutation response extended across the peptide–HLA interface, where the largest updates were carried by the outgoing edges of P1 and the incoming edges of P9, the two positions seated in the groove pockets, rather than by the substituted P3. The HLA–HLA block, by contrast, was almost unchanged, with a mean magnitude of 0.087 against 0.450 for the peptide–peptide block, as expected for two peptides presented by the same allele.

In the experimentally determined TCR-pMHC complex between the HLA-C*08:02-presented KRAS G12D nonamer and TCR9a, a nonamer-reactive clonotype from the therapeutic tumor-infiltrating lymphocyte (TIL) infusion (PDB 6ULN)^61^, P7 sits at the center of TCR recognition. Under a 4.5-Å heavy-atom cutoff, TCR9a contacts P2 and P4–P7 (**Fig. 5e**). P7 Lys contributes the largest buried surface area at the TCR interface (82.0 Å^2^ buried, with a minimum distance to TCR9a of 2.57 Å). P3 Asp, by contrast, lies 5.09 Å from the nearest TCR atom and buries no surface. P8 Ser also buries surface (14.3 Å^2^), but its nearest TCR atom is 5.49 Å away, outside the contact cutoff.

Together, these observations link the model’s computation to the structural basis of recognition, although `iPepFoundIMM` takes only peptide and HLA groove residues as input. The changes associated with the P3 substitution extend to pair updates involving P7, including the direct P3 *→* P7 edge. In the crystal structure, P7 contributes the largest buried surface area at the TCR interface.

Contrastive TRI further identifies the contributions of the individual HLA gates to these leading pair updates (**Fig. 5f** ). Because `iPepFoundIMM` encodes HLA groove residues by their physicochemical properties without positional encoding, gates distinguish amino-acid classes rather than individual positions. The HLA-C*08:02 pseudo-sequence contains 15 such classes, with classes represented by a single residue labeled by its position. The highest-scoring triad links the mutated P3 Asp to P7 Lys through HLA Phe116. The same gate also links P6 Gly to P7 Lys and P3 Asp to P1 Gly, making Phe116 the most frequent gate among the eight triads. P1 Gly participates in six of the eight triads, including two that connect it to P7 Lys through the HLA Ala class and HLA Val76. Together, these triads connect the mutated position P3 and peptide position P1 to the TCR-facing hotspot at P7 through a small set of groove residue classes.

Finally, we asked whether the HLA gates associated with the P3 mutation were aligned with the structural contacts in the mutant pMHC structure (PDB 6ULI; **Fig. 5g**). We ranked the 15 HLA classes by summing their absolute contrastive TRI relevance across pair updates involving P3, which measures their contribution to differences between mutant and wild-type pair updates. To account for differences in class size (one to nine residues), we normalized each class’s total relevance by its number of residues. The three classes containing P3-contacting residues (Arg, Tyr, and Lys) ranked second, third, and fourth. The Arg class includes Arg97 and Arg156, both of which contact P3, with Arg156 forming the observed salt bridge. The Tyr class includes the P3-contacting residues Tyr9, Tyr99, and Tyr159. The Lys class contains Lys66, which lies within 4.5 Å of both peptide P3 and TCR9a in the TCR9a-bound complex (PDB 6ULN). The top-ranked Thr class includes Thr163 at the TCR9a interface. However, Phe116, which gated the leading individual triad, ranked eighth when relevance was aggregated across P3-related edges and does not contact P3. Together, these findings link mutation-associated changes in the model’s pair updates to structurally relevant HLA groove residues, although high gate relevance does not necessarily imply physical contact.

`iPepFound` **expands the reach and diversity of patient-specific vaccine shortlists** We next evaluated whether `iPepFound`-based ranking of peptides could prioritize mutations for inclusion in a patient-specific cancer vaccine shortlist of 20 candidates. We used the 96-patient NCI Surgery Branch cohort of Gartner et al.^62^, processed by Muller et al.^63^. The analysis included 13,302 screened mutation-derived peptides, typically 25 residues long, of which 186 elicited a CD8^+^ T cell response from the patient’s own tumor-infiltrating lymphocytes. Patients had a median of one recognized mutation (IQR 1–2, range 1–11) among a median of 128.5 screened 25-mers (IQR 89.8–181.2, range 1–679). We enumerated all 8–12-mers containing an altered residue and paired them with each patient’s recorded HLA-A, HLA-B, and HLA-C alleles, yielding 3,857,069 peptide–HLA candidates, a 290-fold expansion over the screened long-peptide set (**Methods**). This candidate set was identical to the one provided by Muller et al. for the same mutations, with precomputed scores for all comparator methods. Each mutation was assigned the score of its highest-ranked peptide–HLA candidate. We evaluated prioritization using patient-level Success@*N*, the fraction of patients with at least one recognized mutation among their top *N* (20 by default), and target-level Success@*N*, the fraction of validated targets ranked within the top *N* (20 by default). We also report the number needed to screen (NNS), the rank of the first recognized mutation. All comparisons in **Fig. 6** used the comparator scores precomputed in the source study by Gartner et al., including those from NetMHCpan-4.0. For the Ketelaars analysis, we used the NetMHCpan-4.1 scores supplied with that dataset (**Supplementary Fig. S5**).

**Figure 6:**
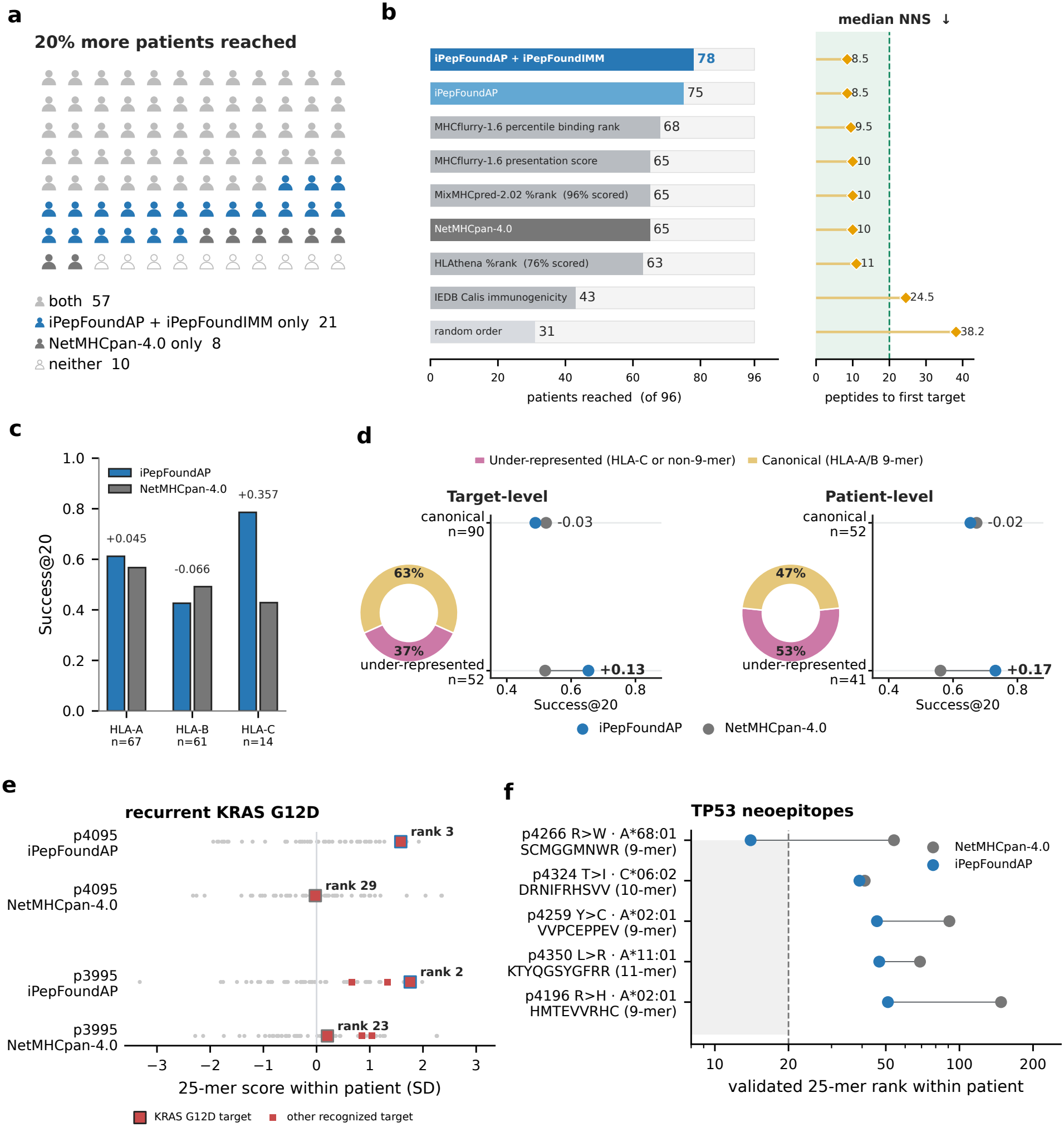
A peptide foundation model expands the reach and diversity of fixed-budget neoantigen shortlists. Panels (**a**,**b**,**e**,**f** ) use the 96-patient NCI Surgery Branch cohort of Gartner et al.^62^. Comparator scores, including those from NetMHCpan-4.0, were obtained directly from the source study. Panels (**c**) and (**d**) use the 142 validated neoepitopes with assigned HLA restrictions and lengths, drawn from 77 of the 96 patients. Patient-level Success@20 is the fraction of patients with at least one validated mutation among their top 20. Target-level Success@20 is the fraction of validated neoepitopes ranked within the top 20 ranked candidates. **(a)** Patient glyphs show Success@20. Our shortlist reaches 78 of 96 patients, compared with 65 of 96 for NetMHCpan-4.0. **(b)** Zero-shot comparison on the same patients across nine methods. Bars show the number of patients reached, and the number needed to screen (NNS) is the median rank of the first validated target. **(c)** Bars show target-level Success@20 (*y*-axis) for iPepFoundAP and NetMHCpan-4.0 among the 142 validated neoepitopes, stratified by HLA locus (*n* per stratum, *x*-axis), with the iPepFoundAP-minus-NetMHCpan-4.0 difference shown above each pair. **(d)** Composition and Success@20 for under-represented neoepitopes (HLA-C-restricted or non-9-mer) and canonical neoepitopes (HLA-A/B-restricted 9-mers). Donut charts show 52 under-represented and 90 canonical neoepitopes (left), and 41 patients carrying at least one under-represented neoepitope versus 36 with none (right). Dumbbell plots compare iPepFoundAP with NetMHCpan-4.0 at the target and patient levels. Patient-level success requires at least one neoepitope of the specified group to rank within the top 20. The patient groups overlap: 41 carry under-represented neoepitopes, and 52 carry canonical neoepitopes, with 16 included in both groups. **(e)** In the two patients (p3995 and p4095) who carry the KRAS G12D mutation, iPepFoundAP ranks the validated mutation second and third within complete fields of 56 and 55 screened 25-mers, compared with 23rd and 29th for NetMHCpan-4.0. **(f)** Five private TP53 targets, each from a different patient and spanning different substitutions, alleles, and lengths, show improved ranks.

We use iPepFoundAP as the primary ranking model and reserve the final 5% of the shortlist for joint prioritization with `iPepFoundIMM`. This approach reflects the larger training dataset available for antigen presentation prediction and the role of presentation as a prerequisite for T cell recognition (**Methods**; **Fig. 4d**).

Our method reached 78 patients, compared with 65 for NetMHCpan-4.0 (scores from Gartner et al.) (**Fig. 6a,b**). Of the 96 patients, 57 were reached by both methods, 21 only by our shortlist, eight only by NetMHCpan-4.0, and 10 by neither. Thus, the 13-patient net gain represents a 20% increase over the NetMHCpan-4.0 shortlist (*p* = 0.024, McNemar exact test, two-sided). The median NNS decreased from 10.0 for NetMHCpan-4.0 to 8.5 for iPepFoundAP. Among the comparators, the MHCflurry-1.6 percentile binding rank reached the most patients (68 of 96, median NNS of 9.5). Our shortlist reached 10 more patients, although the difference was not statistically significant (18 patients reached only by our method versus eight only by MHCflurry-1.6, *p* = 0.076, two-sided McNemar exact test). The MHCflurry-1.6 presentation score and MixMHCpred-2.02 each reached 65 patients (median NNS of 10.0), HLAthena reached 63 (median NNS of 11.0), and the IEDB Calis immunogenicity score reached 43 (median NNS of 24.5).

We next examined whether the coverage gains varied by peptide length and HLA locus. Among the 186 recognized mutations, 142 had an experimentally resolved minimal epitope with a known length and restricting allele, spanning 77 of the 96 patients. Compared with NetMHCpan-4.0, our method showed +0.045 (95% CI *−*0.060 to +0.149), *−*0.066 ( *−*0.213 to +0.082) and +0.357 (+0.143 to +0.643) performance gains in Success@20 for HLA-A, -B, and -C neoepitopes, with the largest gain for HLA-C (**Fig. 6c**). We next focused on neoepitopes restricted by HLA-C or with lengths other than nine residues (**Fig. 6d**). This subset comprised 52 of the 142 resolved neoepitopes and 41 of the 77 patients, representing a sizable portion of the whole cohort. At the target (peptide) level, iPepFoundAP recovered 65.4% of these neopeptides within the top 20 (Success@20), compared with 51.9% for NetMHCpan-4.0 (difference +0.135, 95% CI +0.019 to +0.250). At the patient level, Success@20 was 0.732 versus 0.561 (difference +0.171, +0.049 to +0.317). For HLA-A/B-restricted 9-mers, iPepFoundAP performed slightly worse, with differences of *−*0.03 at the target level and *−*0.02 at the patient level. These decreases were smaller in magnitude than the gains for HLA-C-restricted or non-9-mer targets.

We examined whether the greater improvement for non-9-mer epitopes was also observed in the independent Ketelaars cohort^64^, comprising 8,095 tested peptide–HLA examples from 26 patients (**Supplementary Fig. S5a**). Within each peptide-length group, iPepFoundAP exceeded NetMHCpan-4.1 in AUROC by 0.013 for 9-mers (22 positives), 0.035 for 10-mers (nine positives), and 0.162 for 11-mers (three positives). When we evaluated 10- and 11-mers together, the AUROC difference was 0.061 (95% CI +0.011 to +0.126), based on 12 positive examples.

Two KRAS G12D cases illustrate how a modest cohort-wide improvement can change an individual patient’s shortlist (**Fig. 6e**). iPepFoundAP ranked the mutation second in patient p3995 and third in p4095, compared with 23rd and 29th under NetMHCpan-4.0. Both methods selected the same peptide–HLA candidate, the decamer `GADGVGKSAL` paired with HLA-C*08:02, so the rank differences did not reflect different peptide candidates. Its scores were 1.76 and 1.58 standard deviations above the respective patient-specific means under iPepFoundAP, compared with 0.20 and *−*0.02 under NetMHCpan-4.0. Thus, iPepFoundAP distinguished the target more clearly from other candidates and placed it within the top 20 in both patients. A complementary TP53 analysis examined five patient-specific mutations across five patients, four restricting HLA alleles, and three peptide lengths (**Fig. 6f** ). The validated targets improved in rank from 54, 41, 91, 69, and 148 under NetMHCpan-4.0 to 14, 39, 46, 47, and 51 under iPepFoundAP, respectively. All five targets ranked higher with iPepFoundAP, although only the HLA-A*68:01-restricted `SCMGGMNWR` target entered the top 20.

## Discussion

In this study, we introduced `iPepFound`, a peptide foundation model for MHC class I antigen presentation and subsequent T cell recognition. We pretrained it on approximately 233 million 8-14-mers from the human proteome and 198 viral proteomes, using three complementary objectives: masked residue prediction, context-residue reconstruction, and origin discrimination. The learned representation encodes immunological and structural properties of peptides. Linear probes trained on the frozen `iPepFound` representation recovered key immunological properties more accurately from `iPepFound` than from ESM-2 or ProtBERT, which were trained on general protein sequences. Peptides formed local neighborhoods concordant with the supertype of their cognate allele. Along the self–foreign axis, experimentally observed autoimmune epitopes shifted toward the foreign end relative to other self peptides across all seven diseases tested. This pattern emerged despite pretraining on human-versus-foreign origin labels without any supervision for autoimmunity. Overall, these results show the effectiveness of our domain-specific foundation model for short peptides when compared to general protein language models.

The learned representation also transferred across the stages of antigen processing and presentation. By training lightweight task-specific predictors, `iPepFound` matched or exceeded published state-of-the-art performance on proteasomal cleavage, TAP transport, pMHC binding, pMHC stability, and antigen presentation. These results suggest that a shared peptide representation can reduce the need for specialized architectures for individual tasks. For immunogenicity, `iPepFoundIMM` extends this representation by modeling interactions between peptide and HLA groove residues through pair states refined by triangular multiplicative updates.

The triangular architecture of `iPepFoundIMM` also enables interpreting how the model integrates information across peptide and HLA residues. We developed triangular relational inference (TRI) to quantify the contributions of individual residue triads to residue-pair representation updates. TRI shares the principle of proportional relevance redistribution with layer-wise relevance propagation (LRP)^65^. Whereas LRP traces a prediction back through successive network layers, TRI resolves how a third residue contributes to the learned relationship between a pair of residues. Contrastive TRI further reveals how these contributions change upon mutation. In the KRAS G12D neoepitope, this analysis highlighted HLA groove residues linking the mutated residue to the TCR-facing recognition hotspot. More broadly, TRI could facilitate the interpretation of triangular multiplicative updates in models of other protein interactions and biomolecular complexes.

We then examined whether these gains could improve neoantigen prioritization for personalized cancer vaccines. On each patient’s complete mutation-derived candidate set, `iPepFound`-based ranking reached 78 of 96 patients at a top-20 budget against 65 for NetMHCpan-4.0, and lowered the number needed to screen. The advantage was concentrated on HLA-C-restricted and non-9-mer peptides. These gains may reflect pretraining on a large corpus of 8–14-residue peptides, allowing the model to learn features beyond those represented in labeled presentation datasets. Improving coverage of under-represented HLA alleles and peptide lengths is important to avoid overlooking potential neoantigens in patients with diverse HLA genotypes. Our findings suggest that `iPepFound` could broaden the range of patients considered for personalized cancer vaccines.

Several limitations should be noted. `iPepFoundIMM`, like many existing immunogenicity predictors^66^, estimates whether a peptide–HLA complex is likely to elicit a T cell response, without explicitly modeling the TCR repertoire. This setting is consistent with neoantigen selection strategies used in several personalized cancer vaccine trials, in which candidates were prioritized using predicted peptide–HLA binding or presentation, mutant expression in tumor cells, and mutational features, without reported use of patient-specific TCR sequences^7,67,68^. However, the same peptide–HLA complex may elicit different responses across individuals with distinct TCR repertoires. Extending the peptide–HLA pair representation to include TCR residues could enable receptor-specific predictions.

Our pretraining corpus samples one representative per viral family. Extending it to additional human pathogens, bacterial proteomes, and non-canonical translation products could capture immunologically relevant variation beyond the foreign sequences currently sampled. The architecture could also be adapted to MHC class II, where the open-ended binding groove allows peptides to bind in different alignments, motivating our relational modeling. Additional factors such as source-protein abundance, wider cleavage context, and transcription level could be considered for pretraining. Our model uses unmodified amino-acid sequences and therefore does not capture post-translational modifications such as phosphorylation, which can alter peptide anchoring and generate epitopes absent from the thymic self repertoire^69,70^. Our model scores are not calibrated and are only useful for ranking. Finally, the ranking results are retrospective. Prospective validation of T cell responses to `iPepFound`-selected neoantigens would strengthen these findings.

Together, our findings show that peptide-focused pretraining improves on general protein language models, producing representations that transfer across antigen processing, presentation, and immunogenicity tasks. These results support domain-specific pretraining as a foundation for broader neoantigen prioritization across HLA alleles and peptide lengths.

## Methods

### Pretraining corpus construction

We constructed the proteome-derived corpus by enumerating all overlapping 8–14-residue peptides from the UniProt^71^ *Homo sapiens* proteome (UP000005640) and 198 complete-genome viral assemblies from NCBI RefSeq^72^, using one assembly per viral family. The human FASTA files contained 83,526 protein records, including 20,416 manually curated UniProtKB/Swiss-Prot records and 63,110 computationally annotated UniProtKB/TrEMBL records. Enumeration yielded 212,006,072 human and 19,358,129 viral peptide occurrences (**Supplementary Table S1**). Each occurrence was annotated with its sequence, length, five upstream and five downstream residues, and a binary human-versus-foreign origin label. We further supplemented the corpus with 2,002,389 8–14-residue peptide sequences from the Immune Epitope Database (IEDB)^17^ that were not already present in the proteome-derived corpus, without restriction on source organism. Human-derived peptides were labeled as self and all others as foreign. Because the flanking residues for these peptides are unavailable, they were excluded from the context-residue reconstruction loss while contributing to the masked-residue prediction and origin discrimination losses (details in the following section).

The final dataset was stored in an HDF5 file and contained 233,366,590 examples. A deterministic split assigned 99% of the examples to training, yielding 231,032,925 training examples, comprising 210,965,462 human-labeled (self) and 20,067,463 foreign-labeled (mostly viral) examples. The remaining 2,333,665 examples formed the pretraining evaluation set.

`iPepFound` **architecture, objectives and pretraining** `iPepFound` is a bidirectional transformer^73,74^ that takes amino acid tokens as input, utilizing learned positional embeddings and a prepended `[CLS]` token to capture peptide-level representations. The default ‘mega’ model comprises 12 Transformer blocks with a hidden dimension of 1,024, 16 attention heads, a feed-forward dimension of 4,096, and a dropout rate of 0.1, for approximately 150 million parameters in total. We also trained models ranging in size from approximately 5 million to 513 million parameters.

Pretraining jointly optimized three objectives:

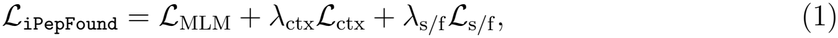

where *L*_MLM_, *L*_ctx_ and *L*_s*/*f_ denote the losses for masked-residue prediction, context-residue reconstruction, and self/foreign origin discrimination, respectively. The weights *λ*_ctx_ and *λ*_s*/*f_ were both set to 0.1.

Masked-residue prediction uses a base masking rate of 15%. The context-residue reconstruction head predicts the five source-protein residues on either side of the peptide from its `[CLS]` representation:

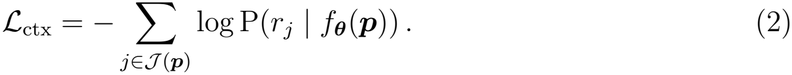

Here, ***p*** is the input peptide token sequence, and *f*_***θ***_(***p***) is its `[CLS]` representation produced by the encoder with parameters ***θ***. The target *r*_*j*_ is the residue token at flank position *j*, with *j = −1* and *j* = 1 denoting the residues immediately preceding and following the peptide, respectively. The set *J* (*p*) ⊆ {−5, …, −1, 1, …, 5} includes only positions within the source protein, omitting those beyond either protein terminus. At each flank position, the head produces a separate softmax distribution over the full token vocabulary, including 20 amino acid tokens and five special tokens following the BERT convention^74^ (`[PAD]`, `[UNK]`, `[CLS]`, `[MASK]`, and `[SEP]`). In practice, however, only the 20 amino acids appear as reconstruction targets. Technically, both ***p*** and *r*_*j*_ are realizations of random variables over the token vocabulary. For simplicity, we directly refer to these variables by the peptide sequences and amino acids they denote.

The origin discrimination head predicts human or foreign origin from the `[CLS]` representation using binary cross-entropy:

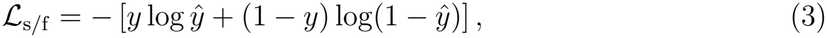

where *y ∈* {0, 1} encodes peptide origin and *ŷ* is the predicted probability.

Pretraining used AdamW^75^ with a learning rate of 10^*−*4^, weight decay of 0.01, and first- and second-moment decay rates of *β*_1_ = 0.9 and *β*_2_ = 0.98, respectively. A batch size of 512 with gradient accumulation over four steps yielded an effective batch size of 2,048. Training used mixed precision^76^, gradient-norm clipping at 1.0, and 10,000 warm-up steps followed by cosine learning-rate decay^77^. Sampling was balanced between human and foreign examples. We selected the checkpoint with the lowest joint loss on the pretraining evaluation set.

### Finetuning architecture

The pretrained `iPepFound` backbone maps each peptide of length *L* ∈ {8, · · ·, 14} to residue representations **H***∈* ℝ^*L×d*^, where *d* = 1, 024 is the dimension of representations (excluding the `[CLS]` token representation). We selected the Transformer layer *ℓ* used to extract these representations based on validation performance and write **H** in place of **H**^(*ℓ*)^ for simplicity. The validation data also determined whether the backbone remained frozen or was unfrozen.

Following NetMHCpan^18,78^, we represent each HLA class I allele by a pseudo-sequence of 34 polymorphic residues lining the peptide-binding groove. Each residue was encoded by five Atchley factors, standardized numerical descriptors of physicochemical properties of amino acids. Concatenating these factors across the 34 residues yielded a *d*_*m*_ = 34 *×* 5 = 170-dimensional vector 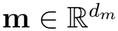 (**Fig. 1d**).

For peptide-only tasks, attention pooling summarizes the residue representations in **H**, and a two-layer multi-layer perceptron (MLP) decoder *f* : ℝ^*d*^ *→* ℝ produces a scalar output:

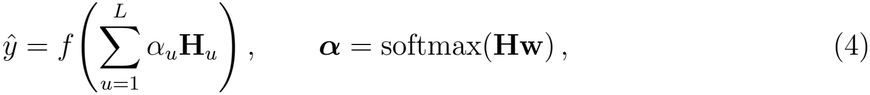

where **H**_*u*_ ∈ ℝ^*d*^ is the representation at peptide position *u* and **w** ∈ ℝ^*d*^ is a learnable vector. The attention weights ***α*** ∈ ℝ^*L*^ sum to one across peptide positions. For TAP regression, *ŷ* is the predicted transport score. For CLV classification, *ŷ* is a logit, converted to a cleavage probability by the sigmoid function *σ*(*ŷ*). The pooling vector **w** and decoder *f* (*·*) are trained separately for each task.

Allele-dependent tasks use two independently parametrized HLA-conditioned attention pools: one over all peptide residues and one over terminal windows comprising the first and last four residues. For each pool *τ* ∈ {full, terminal}, **H**^(*τ*)^ contains the corresponding peptide representations. Keys and values are projected from these representations, and the query is projected from the HLA-allele vector **m**:

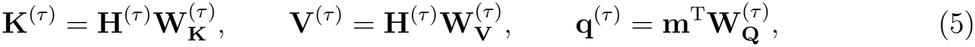

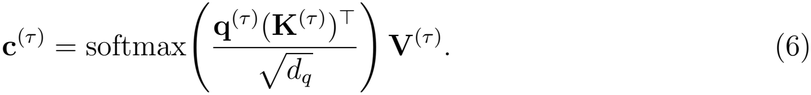

Here, 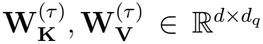 and 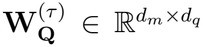 are pool-specific projection matrices, and *d*_*q*_ = 128 is the query, key, and value dimension. Each pool uses a single attention head and produces a pooled vector, 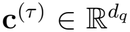 . The two pooled vectors, **c**^(full)^ and **c**^(terminal)^, are concatenated with **m** to form a 426-dimensional vector that is passed to the task-specific decoder.

### Details on task-specific training

Unless otherwise specified, we used AdamW with a weight decay of 0.01 and a cosine learning-rate schedule following one warmup epoch. The learning rate was 7 *×*10^*−*4^ for the task head, and 3 *×*10^*−*5^ for the unfrozen upper `iPepFound` layers, with a layerwise decay factor of 0.9. Classification tasks used binary cross-entropy loss. For each task, we selected the checkpoint achieving the best performance on its designated validation metric. Summary statistics for each task’s training and validation datasets are provided in **Supplementary Table S2**.

The pMHC Binding (BD) and antigen presentation (AP) models used the same HLA-conditioned pooling architecture. Both were trained for three epochs with a batch size of 2,048 and the top four Transformer layers unfrozen. Checkpoints were selected by validation AUPRC. For BD, we took an ensemble of five models initialized from CLV checkpoints. For AP, we initialized the model from a BD checkpoint and used a single checkpoint for prediction.

For immunogenicity (IMM), we pretrained the projection layers, PairFormer blocks, and attention pooling layers first on AP and then on BD. We subsequently froze these components and trained only the final classification head, an MLP with one 128-unit hidden layer, on the BigMHC IMM training split. The `iPepFound` encoder remained frozen throughout. We trained the classification head for 50 epochs with a batch size of 64, a learning rate of 1 *×* 10^*−*3^ and a weight decay of 0.003. Checkpoints were selected by validation AUPRC, and predictions were ensembled across three models.

For C-terminal cleavage (CLV), we fine-tuned the full Transformer layers for six epochs with a batch size of 256, a head learning rate of 3 *×*10^*−*4^, and a layerwise decay factor of 0.95. Checkpoints were selected by validation AUROC, and predictions were averaged across two models.

pMHC stability (STAB) was trained in two stages. In the first stage, we trained nine models initialized either directly from CLV checkpoints or through the CLV-to-BD cascade. Each model was trained on the SPEARMINT^39^ discovery set to predict log(1 + *t*_1*/*2_), where *t*_1*/*2_ is the half-life in hours. We trained with Huber loss^79^ with a transition parameter of 1.0 for 40 epochs, selecting checkpoints based on validation Spearman correlation coefficients. Predictions from nine models were ensembled. In the second stage, we followed SPEARMINT’s assay-conditioning approach to account for differences in assay class and temperature across IEDB subsets. We froze the first-stage model and concatenated a learned 32-dimensional assay embedding with a 16-dimensional temperature embedding produced by an MLP to form a 48-dimensional conditioning vector. A two-layer MLP mapped this conditioning vector to feature-wise scale adjustments and shifts, which modulated the 426-dimensional pMHC representation using FiLM^80^. Its output layer was zero-initialized so that modulation initially left the representation unchanged. A new two-layer MLP with 256 hidden units predicted the same log-transformed half-life from the modulated representation. Only the conditioning components and regression head were trained using a total of 8,465 training and 543 validation examples.

TAP transport was predicted using gradient boosting regression on the frozen `iPepFound` embedding-layer features, given the small dataset available for this task. Following DeepTAP^31^, we divided the DS613^81^ development set, comprising 9-mers, into five shuffled folds. For each fold, principal component analysis (PCA) reduced the 1,024 features at each peptide position to 20, yielding 9 *×* 20 = 180 features per peptide. PCA and subsequent feature standardization were trained only on the four training folds. We trained a scikit-learn 1.7.2^82^ `GradientBoostingRegressor`^83^ with 500 trees, a maximum depth of 3, a learning rate of 0.03, and a subsampling rate of 0.8. Each of the five models predicted TAP transport for the held-out DS613 test set using preprocessing parameters learned from its training folds. We averaged their predictions, following DeepTAP.

Cascade transfer was used for STAB, BD, AP, and IMM. For tasks using cascade transfer, we initialized the downstream model from the upstream checkpoint with the best validation performance. We constructed the downstream model for its task and loaded upstream parameters with matching names and tensor shapes. Compatible prediction-head parameters were retained, whereas heads were discarded when the objective or dimensions differed, as in classification-to-regression transfer. The initialized model was then trained solely on the downstream task’s data, loss, and validation criterion. Thus, tasks were trained sequentially rather than jointly. Ensembling combined predictions after downstream training and was separate from checkpoint transfer.

### Benchmark datasets and evaluation

Summary statistics for the test datasets used for each task are provided in **Supplementary Table S3**. For proteasomal C-terminal cleavage, we used the dataset curated by Ziegler et al.^30^, with leakage removed across train, validation, and test splits. The dataset contains sequence windows centered on candidate cleavage sites, each with a binary cleavage label. Models were evaluated by AUROC on the test set of 113,122 windows, including 19,838 positives. For TAP transport, we used DS613^81^, the dataset used by DeepTAP^31^. It contains 613 nine-residue peptides compiled from Daniel et al.^84^ and the AntiJen database^85^, each labeled with its log binding affinity relative to the reference peptide `RRYNASTEL`. We used 490 peptides for development (**Supplementary Table S2**) and reserved 123 for held-out testing, with performance measured by Pearson and Spearman correlations.

The pMHC binding benchmarks use binary peptide–HLA labels. Training and validation data combined the published Anthem training set with binding-affinity records from the NetMHCpan-4.1^19^, MHCflurry-2.0^33^, and BD2013^86^ collections. After preprocessing, we assigned 10% of unique peptides to the validation set, keeping all examples of each peptide in the same split. The Anthem^87^ test contained 84,939 positive peptide–HLA pairs across 113 HLA alleles. We added five human-proteome decoys per positive, yielding 509,634 evaluation examples. The smaller Bonsack^88^ benchmark contains 278 positive pairs derived from HPV16 E6/E7 proteins across seven alleles. Adding five decoys per positive yielded 1,668 examples. AUPRC was the primary metric, with AUROC and precision among the top *N*_+_ as complementary measures in the evaluation set.

For pMHC stability, we used the IEDB test set with 1,133 examples assembled for SPEARMINT^39^. It covers 813 unique peptides and 27 HLA alleles, with 758 purified fluorescence, 217 scintillation proximity, and 158 cellular fluorescence measurements. We evaluated performance by Spearman correlation coefficients across the full test set and within each of the three assay classes. For comparison with MINT-Transfer^39^, we also used the separate SPEARMINT discovery test set of 2,700 measurements obtained by scintillation proximity assay at 37 ^*°*^C. This set was evaluated separately from the IEDB test set.

For antigen presentation (AP), we combined positive samples from the NetMHCpan-4.1^19^, MHCflurry-2.0^33^, HLApollo BM1^20^, and HLAthena^14^ training collections and added five human-proteome decoys per positive. We assigned 10% of unique peptides to the validation set, keeping all peptide–HLA examples of a peptide in the same split. The primary benchmark was the Pyke^53^ monoallelic immunopeptidomics dataset, containing 802,893 peptide–HLA examples, including 38,233 eluted-ligand positives, across 25 HLA-A and HLA-B alleles. We also evaluated all methods on a shared subset of 776,754 examples (“clean”) after excluding peptide–HLA pairs present in our AP training collection, removing 25,220 positives and 919 negatives. For the controlled BigMHC^23^ evaluation, we retained the published training, validation, and test splits. Its test set contained 946,001 examples, including 45,409 positives, across 36 alleles. For the controlled MUNIS^24^ evaluation, we retained the published influenza-derived split and peptide flanking context. Its test split contained 250,296 examples, including 41,671 positives, across 24 alleles. AUPRC was the primary metric, with AUROC and precision among the top *N*_+_ predictions as complementary metrics.

For immunogenicity (IMM), we used the training and validation splits defined by BigMHC. Evaluation covered both microbial antigens and cancer neoepitopes. The HLApollo IEDB microbial antigen set contains 2,345 class I peptide–HLA pairs from infectious-disease studies in human hosts, including 1,701 positives. The BigMHC neoepitope test set combines NEPdb^56^, Neopepsee^57^, TESLA^11^, and MANAFEST^58^. We evaluated 923 examples, including 195 positives. We reported results separately for the MANAFEST subset, which contains 824 examples, including 165 positives, from peptide-stimulated autologous T cell cultures in 16 patients with non-small-cell lung cancer. AUPRC was the primary evaluation metric.

We analyzed the NeoPrecis^42^ CEDAR benchmark separately, retaining its harmonized CEDAR^16^ peptide–HLA T cell assay data and published training, validation, and test splits. Restricting the dataset to class I yielded 4,176 peptide–HLA examples, including 1,050 positives, across 90 alleles. The class I test set contained 618 examples, including 315 positives. Our primary comparison focused on its 450 functional assay examples, including 181 positives across 49 alleles, covering ELISPOT, intracellular cytokine staining, biological activity, and cytotoxicity. AUROC was calculated separately for each assay group.

`iPepFoundIMM` **architecture** `iPepFoundIMM` jointly models residue states and directed pair representation, following the coupled single and pair states of AlphaFold2^48^ and, more closely, the ESMFold trunk^25^ (**Fig. 1e**). The frozen `iPepFound` encoder supplies the peptide state matrix **H**, where each row corresponds to a peptide position, padded to 14 positions and excluding `[CLS]`. The 34 HLA groove residues retain their five Atchley factors^89^ as a matrix **M** *∈* ℝ^34*×*5^ rather than being flattened. Learned projections **W**_**H**_ and **W**_**M**_ map these features to a common dimension *d*_*s*_ = 128. The projected peptide and HLA states are concatenated along the residue dimension to form a representation matrix (or token state) 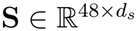 . Indices *i, j*, and *k* denote positions (rows) in this combined sequence: positions 1–14 correspond to peptide residues and positions 15–48 to MHC groove residues. In pair updates, (*i, j*) denotes a directed pair and *k* denotes a third residue through which the pair receives an update.

To align positional information across peptide lengths, we augment each peptide token state by element-wise addition of four learned embeddings. These embeddings encode the residue’s distances from the N- and C-termini, relative position within the peptide, and peptide length. Let 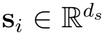denote the resulting state of token *i*. The directed pair tensor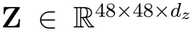, with pair width *d*_*z*_ = 32, combines the source and target token states, their interactions, and the pair’s type and relative position. For each ordered pair (*i, j*), we initialize

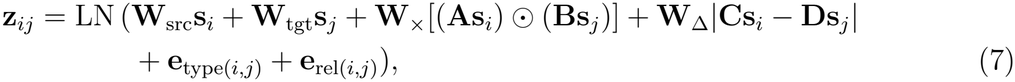

where 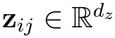 represents the directed pair from token *i* to token *j*. Here, LN denotes layer normalization, *⊙* denotes elementwise multiplication, and |*·*| denotes elementwise absolute value. The learned matrices 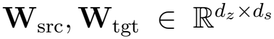 project the source and target states. The matrices **A, B, C**, 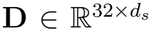 project token states to 32 dimensions, and 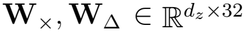 map their elementwise products and absolute differences into the pair space. These projection matrices are shared across all token pairs. The learned pair-type embedding 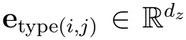 distinguishes peptide–peptide, peptide–HLA, HLA–peptide and HLA–HLA pairs. For peptide–peptide pairs, the learned relative-position embedding 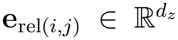encodes the signed offset *i − j*.

The pair representation trunk jointly refines **S** and **Z** through two successive PairFormer blocks. Each block applies the following six updates in sequence, using residual addition (**Fig. 1e**). Throughout, **s**_*i*_ and **z**_*ij*_ denote the most recently updated token and pair states, respectively. In Z2S attention, token states are updated by self-attention with *n*_*h*_ = 4 heads, with pair states providing an additive attention bias. For *h* ∈ {1, …, *n*_*h*_ }, the attention logit from token *i* to token *j* is

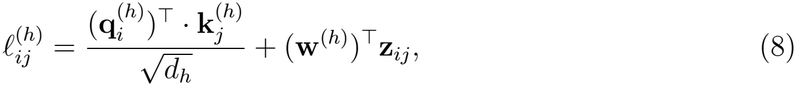

where 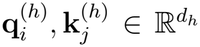 are the query and key vectors derived from the token states, *d*_*h*_ =*d*_*s*_*/n*_*h*_, and 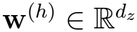 maps the pair state into a scalar bias. The attention output is added residually to the token states. S transition then applies a two-layer GELU feed-forward network independently to each token state, with residual addition.

Next, the S2Z update incorporates the refined token states into the pair representation through a low-rank multiplicative interaction. In contrast to the pair initialization in Eq. (7), the S2Z update applies layer normalization to the input token states and adds the resulting interaction residually to the existing pair representation,

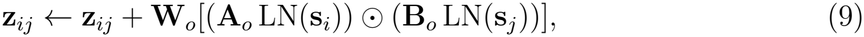

where **A**_*o*_, 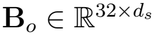 and 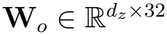are learned projection matrices.

The triangular update refines each directed pair (*i, j*) by combining messages from edges (*i, j*) through each valid third token *k*. Let **x**_*ij*_ = LN(**z**_*ij*_) denote the normalized pair representation following the S2Z update. The outgoing triangular multiplicative update is

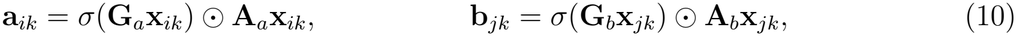

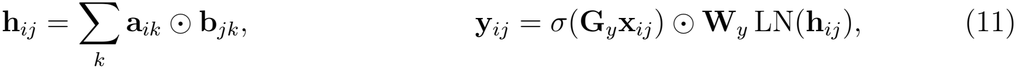

where *σ* denotes the sigmoid function, and the sum excludes masked positions. The matrices **A**_*a*_, 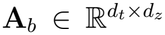 project pair states to the triangle dimension *d*_*t*_, while **G**_*a*_, 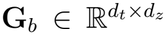 produce their gate inputs. The aggregated message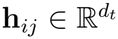 is normalized, projected back to the pair dimension by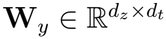, and gated using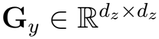. The resulting update is added residually as **z**_*ij*_ *←* **z**_*ij*_ + **y**_*ij*_.

The Z transition then applies a GELU feed-forward network independently to each pair state, with residual addition. Finally, Z2S feedback computes the mean over the token’s outgoing pair states, projects this mean to the token dimension, and adds it residually to the corresponding token state.

After the two PairFormer blocks, attention pooling summarizes the refined token and pair states into two 128-dimensional vectors (**Fig. 1e**). These vectors are concatenated with the 170-dimensional flattened HLA Atchley-factor vector to form a 426-dimensional feature vector. An MLP with one 128-unit hidden layer maps this feature vector to the immunogenicity score.

### Triangular relational inference

Triangular relational inference (TRI) quantifies the contributions of individual residue triads by decomposing the trained model’s outgoing triangular multiplicative update^48^. For each directed edge (*i, j*), this update combines messages from edges (*i, k*) and (*j, k*) through each valid third residue *k*, which we call the *gate* of the triad (*i, j, k*). The gate message and aggregated hidden update are:

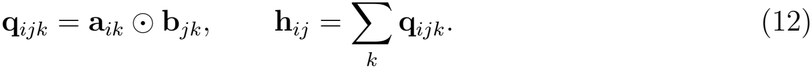

where **a**_*ik*_ and **b**_*jk*_ are the messages defined in the previous subsection.

TRI distributes the resulting pair-state update magnitude ∥**y**_*ij*_∥_2_ among these gates, where **y**_*ij*_ is the gated output of the update and ∥*·*∥_2_ denotes the Euclidean norm. Each gate receives a signed share based on the alignment of its message with **h**_*ij*_:

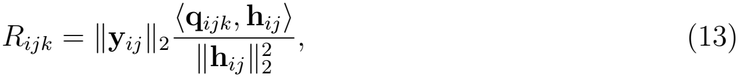

where ⟨*·, ·*⟩ denotes the inner product and *R*_*ijk*_ is the *relevance* assigned to gate *k* for edge (*i, j*). For ∥**h**_*ij*_∥_2_ *>* 0, linearity of the inner product guarantees

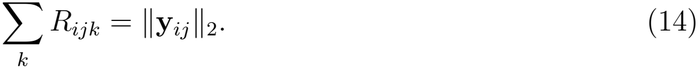

TRI shares the principles of proportional relevance redistribution and relevance conservation with layer-wise relevance propagation (LRP)^65^. Whereas LRP typically propagates relevance from a prediction score backward through successive network layers, TRI locally decomposes the magnitude of a triangular pair-state update into signed contributions from individual residue triads. Positive relevance indicates that a gate’s message aligns with the aggregated hidden update, whereas negative relevance indicates an opposing contribution outweighed by the other gates.

Contrastive TRI compares two peptides by decomposing the difference between their pair-state updates. For case and reference forward passes, we define 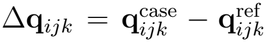and Δ**h**_*ij*_ = ∑_*k*_ Δ**q**_*ijk*_. The contrastive relevance is

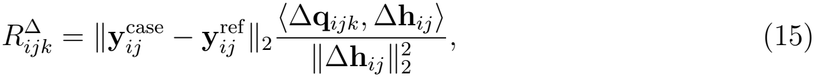

where 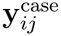 and 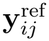 are the pair-state updates in the two passes. For ∥Δ**h**_*ij*_∥_2_ *>* 0, the relevance values sum to the magnitude of the update difference:

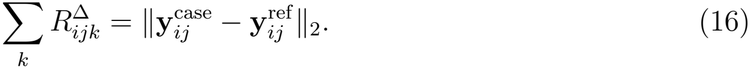

Positive contrastive relevance indicates that a gate’s message change aligns with the change in the aggregated hidden update, whereas negative relevance indicates an opposing contribution.

### Details on the immunological property probing of

`iPepFound` All representation comparison analyses (**Fig. 2**) were conducted using frozen pretrained encoders. Linear probes were trained on standardized peptide embeddings (the final-layer `[CLS]` token embeddings) using *L*_2_-regularized logistic regression (one-vs-rest for supertype classification). For immunogenicity, we used the BigMHC^23^ training split for training (**Supplementary Table S2**) and combined the HLApollo IEDB microbial antigen set^20^ and the BigMHC neoepitope test set for evaluation (**Supplementary Table S3**). For C-terminal cleavage, we used a balanced sample of 100,000 unique 10-mers from the Ziegler et al.^30^ cleavage benchmark. The presentation and binding probes used the eluted-ligand and binding-affinity partitions^90^ of the NetMHCpan-4.0 training collections, respectively. For HLA-supertype probing, we used 57,698 unique peptides from release 2020.12 of the HLA Ligand Atlas^91^. Following the supertype classification of Sidney et al.^92^, we retained ligands representing nine supertypes: A01, A02, A03, A24, B07, B08, B27, B44, and B58. The cleavage, presentation, binding, and HLA-supertype probes were evaluated using fivefold cross-validation. Feature standardization parameters and classifier parameters were estimated using only the training data in each fold.

To examine the self-foreign axis across model scales, we randomly sampled 25,000 human and 25,000 foreign peptides from the pretraining evaluation set. For each model size, we standardized the frozen final-layer `[CLS]` representations and trained a linear discriminant analysis (LDA) classifier on 10,000 peptides of each origin. We projected the remaining 15,000 peptides of each origin onto the resulting discriminant axis, oriented so that higher scores indicated foreign origin.

We assembled the autoimmune epitope set from the IEDB T cell assay CSV export dated 14 July 2026^17^. We retained positive assays with *Homo sapiens* as the epitope source species, MHC class I restriction, and a disease field matching one of 24 autoimmune-disease strings specified before peptide scoring (**Supplementary Table S4**). Disease-specific analyses were restricted to the seven diseases with at least ten clean epitopes (type 1 diabetes, psoriasis, narcolepsy, multiple sclerosis, Graves’ disease, ankylosing spondylitis, and Behçet’s disease). We then retained 8–14-mer base sequences composed exclusively of the 20 standard amino acids. This filtering reduced 576,723 scanned assay examples to 1,155 qualifying examples and 385 unique peptides. Excluding peptides observed only in modified form left 369 peptides for the primary analysis. Candidate controls were drawn from the human UP000005640 proteome and matched to each autoimmune peptide in length. For each autoimmune peptide, we retained the 100 candidates with the smallest *L*_1_ distance between their 20-component amino-acid count vectors, yielding 36,900 matched control examples. To score each autoimmune and control peptide, `iPepFound` NN-to-self and ESM-2 NN-to-self baselines (**Supplementary Fig. S2**) measured the Euclidean embedding distance to the nearest neighbor among 300,000 human peptides sampled from the pretraining corpus.

Larger distances indicate lower similarity to this human reference set. The composition baseline (**Supplementary Fig. S2**) measured sequence log-odds using corpus amino-acid frequencies, ∑_*i*_ log[*p*_foreign_(*a*_*i*_)*/p*_human_(*a*_*i*_)], where *a*_*i*_ is the residue at position *i* and *p*_foreign_ and *p*_human_ are its frequencies in the foreign and human corpora, respectively. For each score, an autoimmune peptide’s displacement was standardized against its 100 matched controls.

We assembled a separate IEDB healthy-donor control set using the same human-source, MHC class I, positive T cell assay, and 8–14-mer filters, but required the disease field to be exactly `healthy` (**Supplementary Fig. S2b**). Self-reactive CD8^+^ T cells can persist in healthy individuals and respond to experimental stimulation without evidence of clinical autoimmunity^93^. This control assessed whether displacement toward the foreign pole was associated with autoimmunity beyond positive T cell-assay status. We excluded autoimmune peptide sequences and peptides from the same parent autoantigen proteins, yielding 830 unique epitopes. Removing four sequences already included among the matched controls left 826 epitopes. These epitopes were not required to be eluted ligands or identified by immunopeptidomics in healthy donors. Autoimmune labels were not used to train `iPepFound` or its downstream prediction heads.

The layer-depth analysis (**Fig. 4g**) probes 13 representations of the frozen `iPepFound`: the embedding layer output (emb), before any attention block, and the hidden state after each of the 12 Transformer blocks (L0–L11), without the final output normalization. For every layer, we pooled representations by taking the masked mean over residue positions, instead of using the `[CLS]` tokens (as in **Fig. 3**), which do not carry meaningful information for the embedding layer output. Each property was evaluated on its corresponding benchmark using the relevant metric: mean residue hydropathy (Kyte–Doolittle GRAVY^59^) and self–foreign origin using the pretraining evaluation partition, HLA supertype using the HLA Ligand Atlas^91^, TAP transport using DeepTAP DS613^31^, C-terminal cleavage using Ziegler Dataset A^30^, and immunogenicity using the combined IEDB microbial antigens and BigMHC neoepitope test sets (**Supplementary Table S3**). We used *L*_2_-regularized logistic regression (*C* = 1.0) for classification tasks or ridge regression (*α* = 1.0) for regression tasks with fivefold cross-validation.

### Details on the structural property probing of

`iPepFound` For the MHC-bound conformation analysis, we used the non-redundant TCRen^50^ structure collection, retaining 126 class I pMHC structures representing 88 unique peptide sequences. Backbone torsion angles *ϕ* and *ψ* were calculated from the 3D atomic coordinates using Biopython^94^ for peptide residues with the required atoms. The median valid interior-residue angles across the 126 structures, *−*81.44^*°*^ for *ϕ* and 137.18^*°*^ for *ψ*, defined the empirical extended reference. For each interior residue with both torsion angles available, we calculated 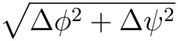, where Δ*ϕ* and Δ*ψ* are the angular differences from the corresponding reference values. The regression target was the mean angular deviation across valid interior residues, averaged across structures sharing the same peptide sequence to yield one observation per unique peptide. We evaluated frozen final-layer `[CLS]` representations using leave-one-peptide-out cross-validation over the 88 sequences. Within each training set, we standardized the representations and trained a ridge regression model using scikit-learn’s `RidgeCV`^82^. Performance was measured by the Spearman correlation coefficient between the observed values and out-of-fold predictions.

For the secondary-structure analysis (**Supplementary Fig. S3b**), we extracted residue-centered 8–14-mer sequence windows from human proteins with predicted structures in the AlphaFold Database^52^. Windows were retained only when every residue had structural coordinates and pLDDT (predicted Local Distance Difference Test) score of at least 70, yielding 78,845 windows from 3,317 proteins. We assigned three-state labels (helix, strand, and coil) using pydssp, and eight-state labels using mkdssp^95^: *α*-helix (H), 3_10_-helix (G), *π*-helix (I), extended strand (E), isolated *β*-bridge (B), turn (T), bend (S), and coil (C). Polyproline-II assignments (P) and unassigned residues were mapped to coil. For each analysis, we sampled 25,000 peptides from 3,232 proteins and evaluated up to 150,000 aligned residue instances. We trained multinomial *L*_2_-regularized logistic regression probes on frozen residue representations using fivefold `GroupKFold` cross-validation, keeping all windows from each source protein in the same fold. Feature scaling parameters were estimated using only the training proteins in each fold. Performance was measured by macro-averaged one-versus-rest AUROC, with uncertainty estimated by bootstrapping at the protein level over 1,000 resamples.

### Patient-specific neoantigen analysis

The primary screened-target analysis used the National Cancer Institute (NCI) Surgery Branch screen of Gartner et al.^62^, obtained from Müller et al.^63^. Each mutation was represented by a single long peptide, and reactivity was measured for that peptide rather than individual minimal epitopes. For missense mutations and in-frame insertions and deletions, this was a 25-residue peptide (25-mer) centered on the altered residue, with up to 12 flanking wild-type residues on either side. For frameshift mutations, the peptide spanned the novel reading frame to the next stop codon and could be longer. For brevity, we refer to all these long peptides as 25-mers. The dataset contained 39,669 such peptides from 96 patients, each with at least one recognized mutation. Of these peptides, 13,311 had screening outcomes. We retained 13,302 screened peptides with at least one valid class I peptide–HLA candidate in the source dataset, giving a median of 128.5 peptides per patient. A mutation was considered recognized if its corresponding long peptide elicited a CD8^+^ T cell response from the patient’s autologous tumor-infiltrating lymphocytes. The final analysis set included 186 recognized mutations (1.40%). For each mutation, we enumerated every 8–12-mer overlapping the altered sequence and paired it with each HLA-A, HLA-B, and HLA-C allele in the patient’s genotype, yielding 3,857,069 peptide–HLA candidates. Of the original 13,311 screened mutations, 12,865 were non-synonymous single-nucleotide variants, 445 were insertions or deletions (337 frameshift and 108 in-frame), and one was a stop-loss. Insertions and deletions contributed 253,391 candidates and four of the 186 recognized mutations. We applied the same ranking procedure to all mutation types.

Each mutation was assigned the highest predicted score across its enumerated candidate peptide–HLA pairs, and mutations were ranked within each patient. Baseline comparator scores were obtained directly from the curated source dataset^62^: NetMHCpan-4.0 eluted-ligand percentile ranks, MHCflurry-1.6 presentation scores and MHCflurry-1.6 percentile binding ranks, MixMHCpred-2.02 and HLAthena percentile ranks, and the IEDB Calis-2013 immunogenicity score. For each comparator, mutations were likewise ranked within each patient using their best-scoring candidate pair. The Ketelaars analysis used NetMHCpan-4.1. Success@*N* is the fraction of patients whose first *N* ranks contain a recognized mutation. The number needed to screen is the rank of the first recognized mutation. We fixed *N* = 20 to approximate the upper end of individualized cancer-vaccine designs^7^.

We used iPepFoundAP as the primary ranking model because antigen presentation is a prerequisite for T cell recognition and iPepFoundAP was trained on a substantially larger dataset (**Supplementary Table S2**), reserving the final 5% of each shortlist for joint prioritization with `iPepFoundIMM`. For the patient-level prioritization analysis, we used an ensemble of five `iPepFoundIMM` models. We first ranked mutations by their highest-scoring peptide–HLA candidate according to iPepFoundAP and retained the top 60 per patient, three times the target shortlist size of 20. The top 19 mutations entered the shortlist directly. The remaining 41 candidates were ranked separately by each model, and the mutation with the lowest geometric mean of the two ranks filled the reserved position. We combined ranks because the models’ scores were not calibrated to a common scale.

For an independent evaluation, we used the Ketelaars et al. dataset, which assayed CD8^+^ T cell recognition of 9–11-mer peptide–HLA (pHLA) complexes using combinatorial pHLA multimers^64^ (**Supplementary Fig. S5**). We used the same peptides that were tested in the source paper. After removing eight duplicate entries for the same patient, peptide, and HLA allele, we retained 8,095 entries from 26 patients, including 34 positive responses. The dataset covered 25 HLA-A and HLA-B alleles. Assays used expanded tumor-infiltrating lymphocytes from 12 patients and peripheral blood mononuclear cells from 14 patients. For comparison, we used the eluted-ligand percentile ranks by NetMHCpan-4.1 provided with the dataset without recalculating them.

## Acknowledgements

We thank Kaiyun Guo for her comments on the manuscript and the members of the Ding group for insightful discussions and support. This work was supported by a Discovery grant from the Natural Sciences and Engineering Research Council (NSERC) of Canada, and a department startup fund from the University of British Columbia (to J.D.). J.D. is a Canada Research Chair and is supported by the Canadian Institutes of Health Research through the Canada Research Chair Program. Computational resources are partially supported by the Canada Foundation for Innovation & John R. Evans Leaders Fund (to J.D.). This research was supported in part through the computational resources and services provided by Advanced Research Computing at the University of British Columbia.

## Author contributions

M.M. developed and implemented the model and conducted the experiments with guidance from J.D. M.M. and J.D. wrote the manuscript.

## Data availability

No new biological specimens, primary sequencing data, or experimental structures were generated in this study. All source datasets were previously published or obtained from public repositories.

The `iPepFound` pretraining corpus was constructed from overlapping 8–14-mer peptides derived from the UniProt human proteome UP000005640 (https://www.uniprot.org/proteomes/UP000005640) and 198 complete-genome viral proteomes obtained from NCBI RefSeq through NCBI Datasets (https://www.ncbi.nlm.nih.gov/datasets/genome/).

Downstream development and evaluation data were obtained from public resources. Proteasomal cleavage data came from Ziegler et al. (https://github.com/ziegler-ingo/cleavage_benchmark), and TAP transport data from DeepTAP DS613 (https://doi.org/10.1016/j.compbiomed.2023.107247). Binding-affinity data combined Anthem (https://github.com/17shutao/Anthem), MHCflurry 2.0^33^, NetMHCpan 4.1^19^, and BD2013 resources. External binding evaluations used Anthem and the Bonsack HPV benchmark (https://doi.org/10.1158/2326-6066.CIR-18-0584). Stability data came from SPEARMINT (https://github.com/dhuvik/spearmint). Antigen presentation data combined HLApollo^20^, HLAthena^14^, MHCflurry 2.0, and NetMHCpan 4.1 resources. External presentation evaluations used the Pyke/SHERPA monoallelic dataset from Supplemental Table S1 of the source study (https://www.sciencedirect.com/science/article/pii/S1535947623000154), BigMHC^23^ (https://github.com/KarchinLab/bigmhc), and MUNIS^24^ (https://github.com/jwohlwend/munis). Immunogenicity data were assembled from public resources used by BigMHC and PRIME^23,41^. Evaluation used the BigMHC neoepitope sets, MANAFEST, the HLApollo IEDB microbial antigen dataset from `BM8_test.csv.tar.gz` in the accompanying Zenodo dataset (https://zenodo.org/records/25398866), and the NeoPrecis harmonization of CEDAR (https://doi.org/10.1038/s41467-026-68651-6).

Representation probing used the HLA Ligand Atlas^91^ (release 2020.12) for HLA-supertype prediction, IEDB T cell assay records^17^ for autoimmune epitope analyses, the TCRen collection of pMHC-I structures^50^ (https://github.com/antigenomics/tcren) for backbone-conformation probing, and AlphaFold Database (https://alphafold.ebi.ac.uk/) structures for secondary-structure probing. The KRAS G12D interpretability case study used RCSB Protein Data Bank entries 6ULI (https://www.rcsb.org/structure/6ULI), 6ULK (https://www.rcsb.org/structure/6ULK), and 6ULN (https://www.rcsb.org/structure/6ULN).

The primary patient-level analysis used the NCI Surgery Branch screening tables of Gartner et al.^62^, covering 96 patients across the original training and test sets (70 and 26 patients, respectively), available from NIH Figshare (https://doi.org/10.35092/yhjc.c.4792338.v2). Data for the Ketelaars combinatorial pHLA-multimer cohort^64^ came from the supplementary file `mmc2.xlsx` accompanying the source publication (https://doi.org/10.1016/j.iotech.2025.101062).

## Code availability

All original code has been deposited at https://github.com/Ding-Group/ipepfound.

## Supplementary figures

**Supplementary Figure S1:**
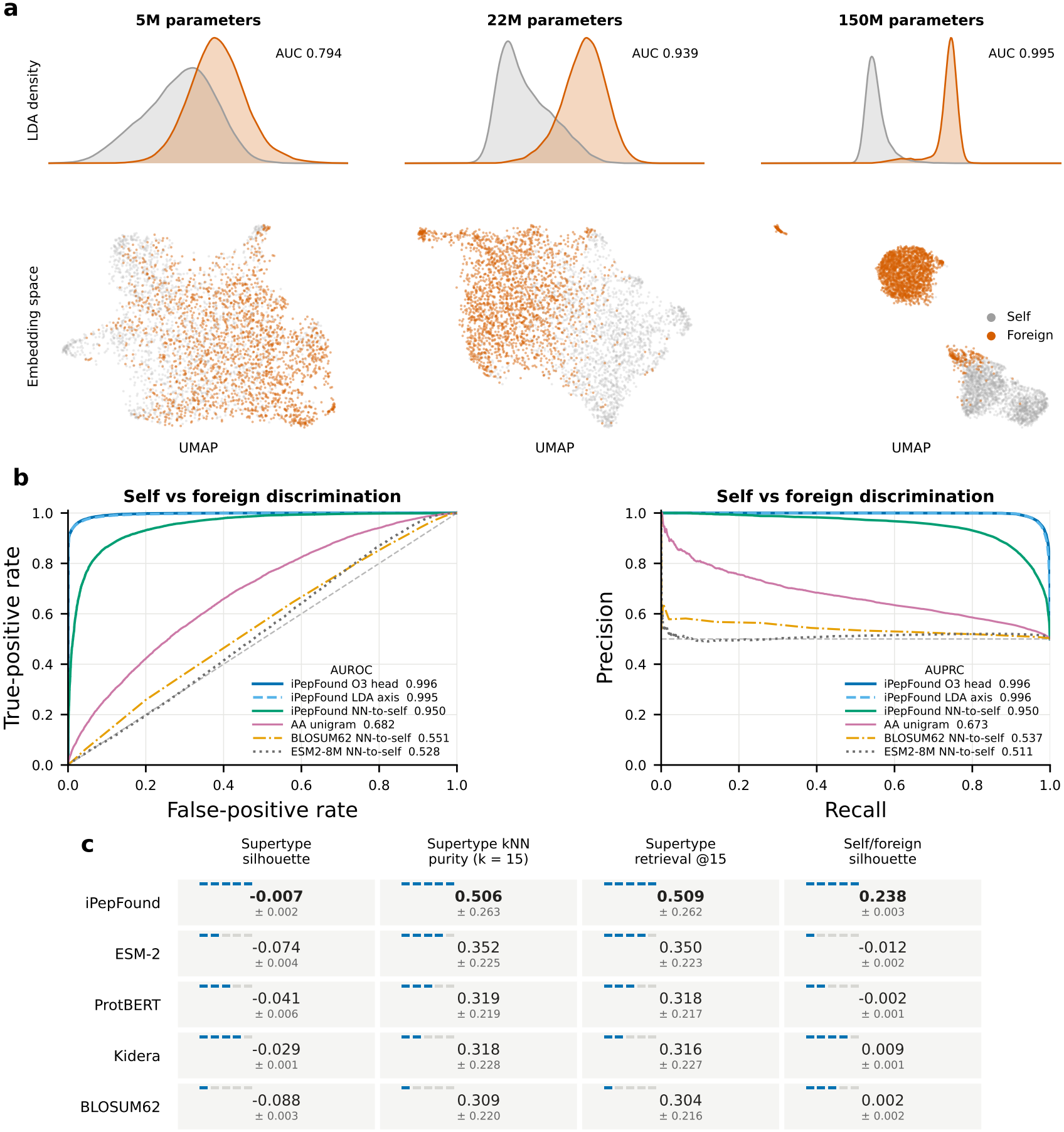
Immunological properties of peptides are encoded in their iPepFound representations. **(a)** Kernel density estimates of the linear-discriminant scores, and UMAP projections for the 5M-, 22M- and 150M-parameter `iPepFound` models. Each dot represents a peptide colored in either orange (foreign) or gray (self). Each AUC quantifies how well the linear-discriminant axis alone separates foreign from self peptides, using peptides held out from the fit. **(b)** Receiver-operating-characteristic and precision–recall curves for held-out human-versus-foreign peptides. O3 is the origin discrimination head. `iPepFound` LDA axis is a linear discriminant fitted to frozen `iPepFound` states. NN-to-self uses nearest-neighbour distance to the human reference set. **(c)** Frozen-embedding metrics for iPepFound, ESM-2, ProtBERT, Kidera factors and BLOSUM62. Each five-segment blue gauge gives the method’s rank for that metric, from one filled segment (lowest) to five (highest). Supertype silhouette is the mean cosine-distance silhouette coefficient across five random 10,000-peptide subsamples. The *±* value is the standard deviation. Each query’s kNN purity is the fraction of its 15 nearest neighbours assigned to the same HLA supertype. Retrieval@15 measures the fraction of the 15 nearest peptides that belong to the same HLA supertype as the query peptide. Self/foreign silhouette is calculated analogously across five random subsamples. Related to **Fig. 2b–c**.

**Supplementary Figure S2:**
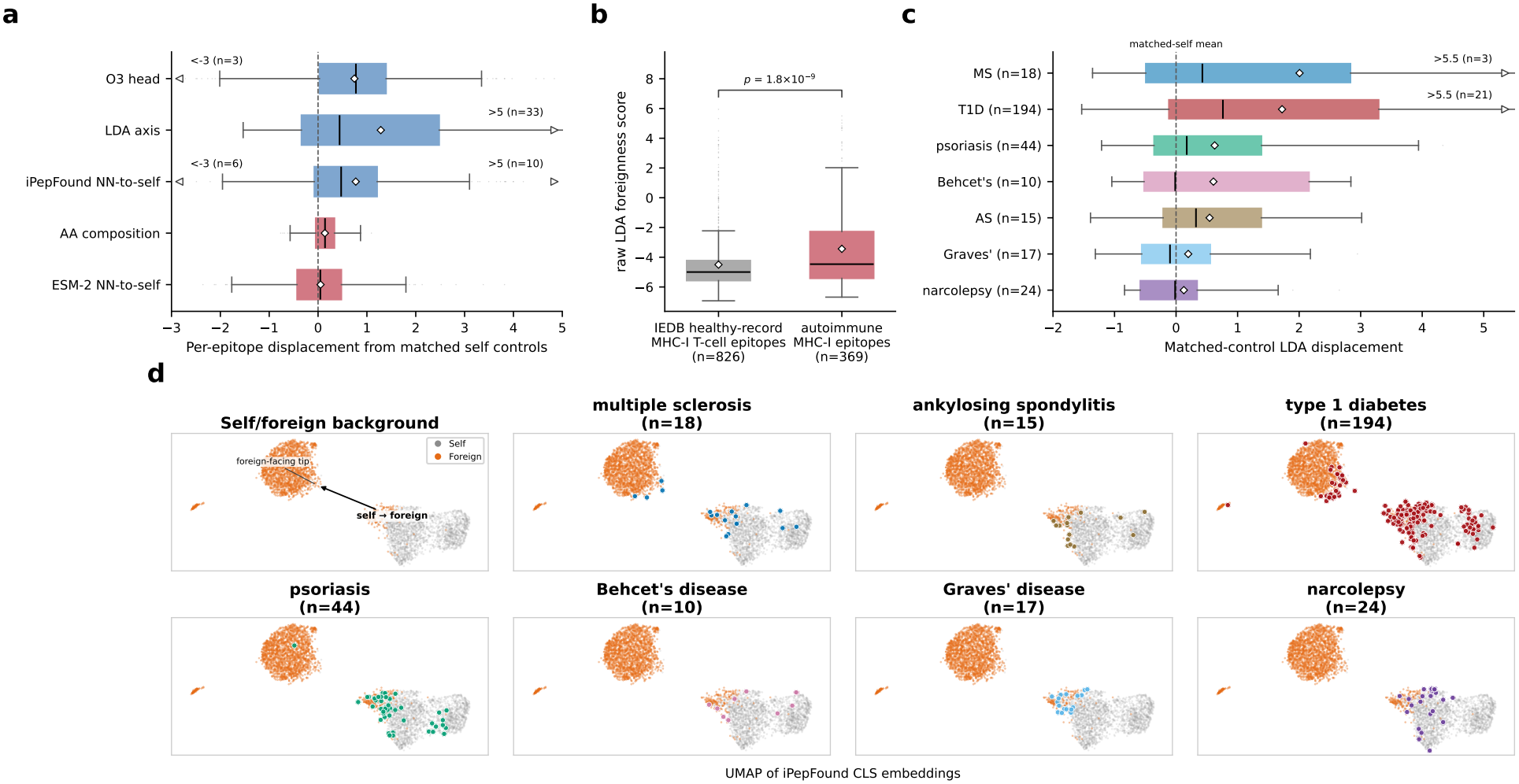
Autoimmune epitopes are displaced towards foreign along the self-foreign axis. **(a)** Box plots showing the per-epitope displacement (*x*-axis) of autoimmune peptides from length- and composition-matched human-proteome controls for the O3 origin discrimination head, a linear-discriminant axis, nearest-neighbour distance, amino-acid composition, and ESM-2 distance (*y*-axis). Displacement is the difference between each autoimmune peptide’s score and the mean score of its 100 matched controls, expressed in units of the controls’ sample standard deviation. Positive values indicate displacement toward the foreign side of each score. Boxes show the interquartile range (IQR), center lines show the median, diamonds show the mean, whiskers extend to the most extreme values within 1.5 times the IQR, and points beyond the whiskers are outliers. Boundary triangles and adjacent labels show the number of values beyond the displayed *x*-axis range. **(b)** Box plots showing raw linear-discriminant scores for positive human-source, class I-restricted T cell epitopes from IEDB records whose disease field was exactly healthy and for autoimmune MHC-I epitopes, after removing autoimmune peptide sequences and peptides from the same autoantigen proteins from the control. Box-plot elements are defined as in panel **a. (c)** Box plots showing matched-control displacement by autoimmune disease. Sample sizes are given beside the disease labels, and box-plot elements are defined as in panel **a. (d)** Disease-specific positions in the UMAP of peptides embedded by iPepFound. The background shows reference self and foreign peptides. Related to **Fig. 2**.

**Supplementary Figure S3:**
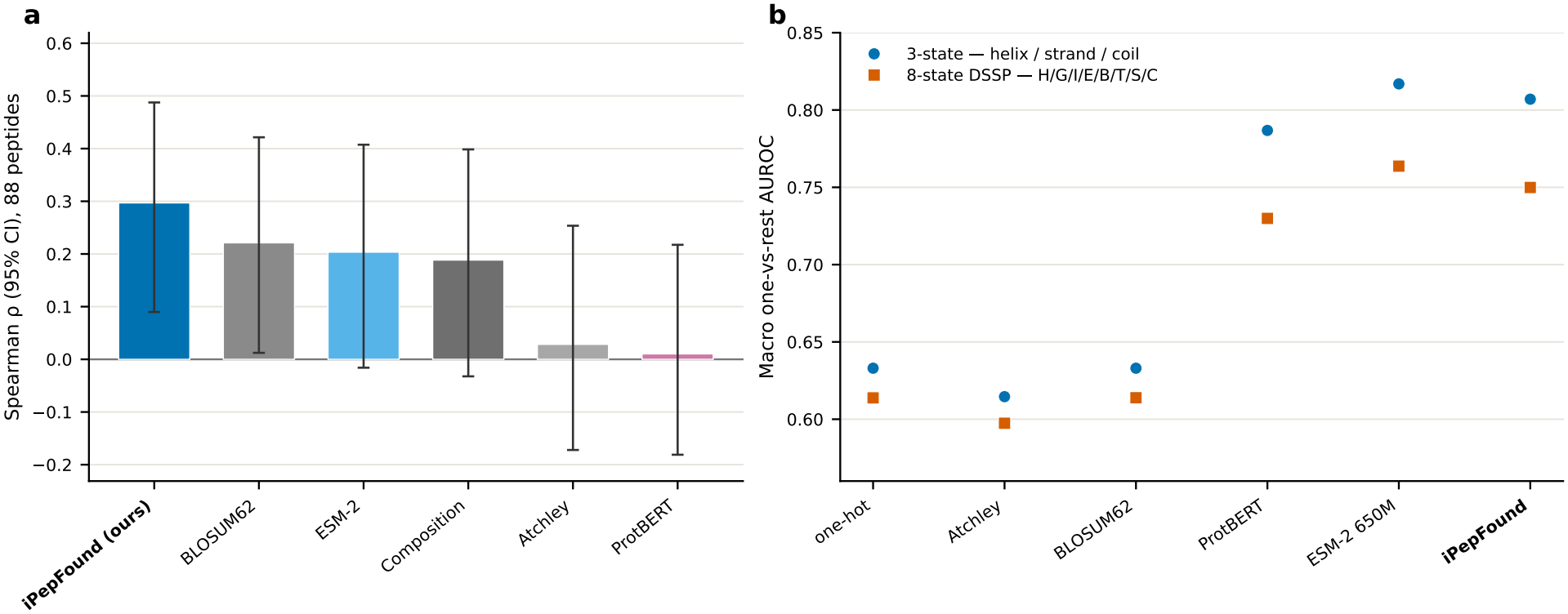
iPepFound representations encode structural information about peptides. **(a)** Bar plot of Spearman correlations between measured and predicted MHC-bound peptide-backbone conformations. Error bars indicate 95% confidence intervals. Correlations were computed on the 88 unique peptide sequences represented by the 126 structures. `iPepFound` is compared with ProtBERT, ESM-2, BLOSUM62, amino-acid composition, and Atchley factors. The bars were sorted in decreasing order. **(b)** Secondary-structure prediction AUROC (*y*-axis) for each representation (*x*-axis). Protein-grouped macro one-versus-rest AUROCs are shown for three-state (helix, strand, and coil) labels and eight-state DSSP classification. Related to **Fig. 2**.

**Supplementary Figure S4:**
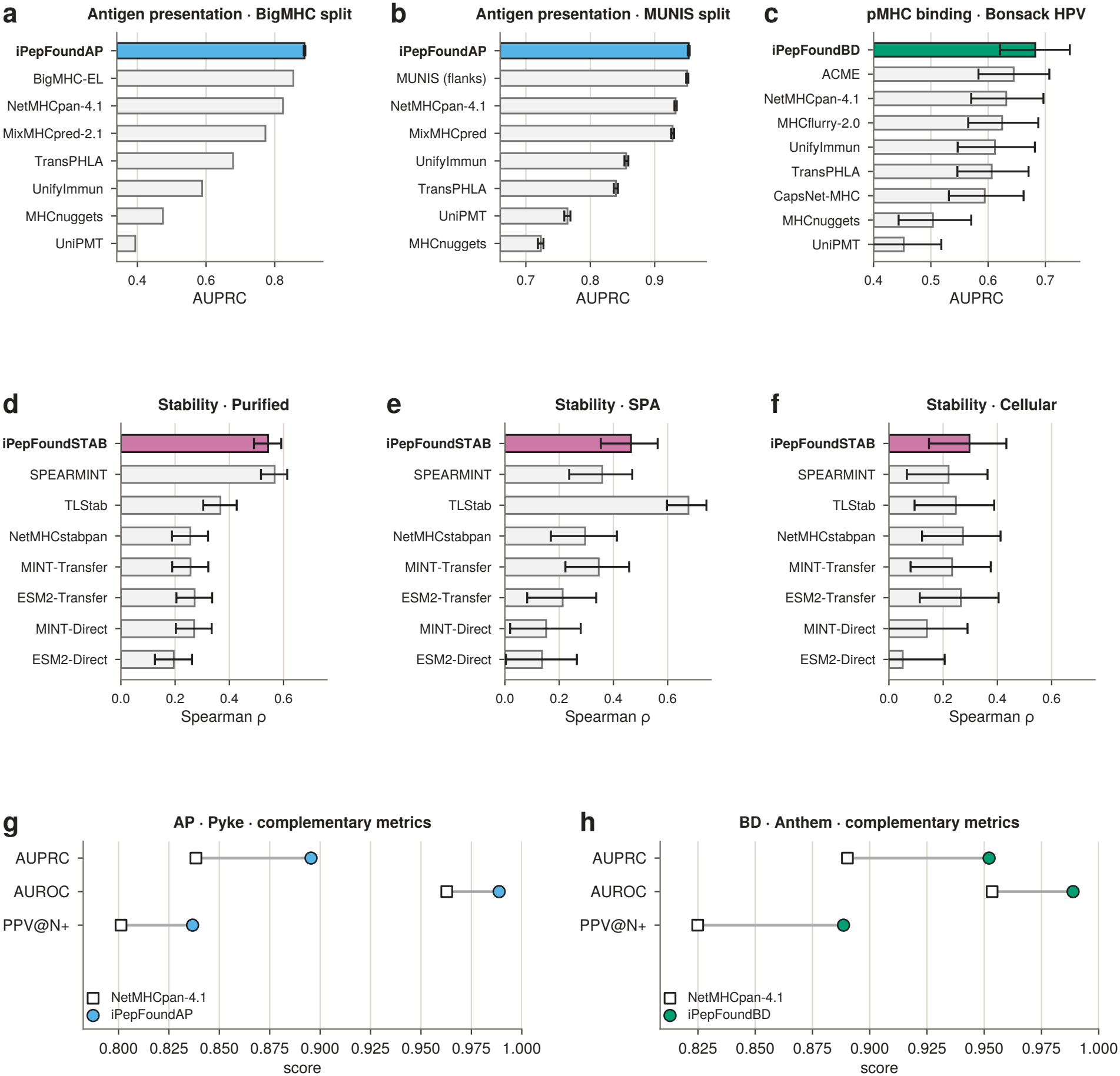
Extended evaluation of antigen presentation, pMHC binding, and pMHC stability. **(a,b)** AUPRC comparison of iPepFoundAP with antigen presentation methods on matched rows of the published BigMHC and MUNIS test splits, respectively. **(c)** AUPRC comparison of `iPepFoundBD` with pMHC-binding methods on the Bonsack HPV benchmark. In panels a–c, capped lines show 95% percentile confidence intervals from 200 bootstrap resamples of peptide–HLA rows. **(d–f)** Spearman correlations between predicted and measured pMHC stability for `iPepFoundSTAB` and other methods on the purified (*n* = 758), SPA (*n* = 217) and cellular (*n* = 158) assay subsets, respectively. Capped lines show 95% confidence intervals. **(g**,**h)** Dumbbell plots comparing iPepFoundAP and `iPepFoundBD` (circles) with NetMHCpan-4.1 (squares) on identical rows of the Pyke antigen presentation and Anthem pMHC-binding benchmarks, respectively. PPV@*N*_+_ is precision among the top *N*_+_ predictions, where *N*_+_ is the number of positive examples. Higher values indicate better performance for all metrics. Related to **Fig. 3**.

**Supplementary Figure S5:**
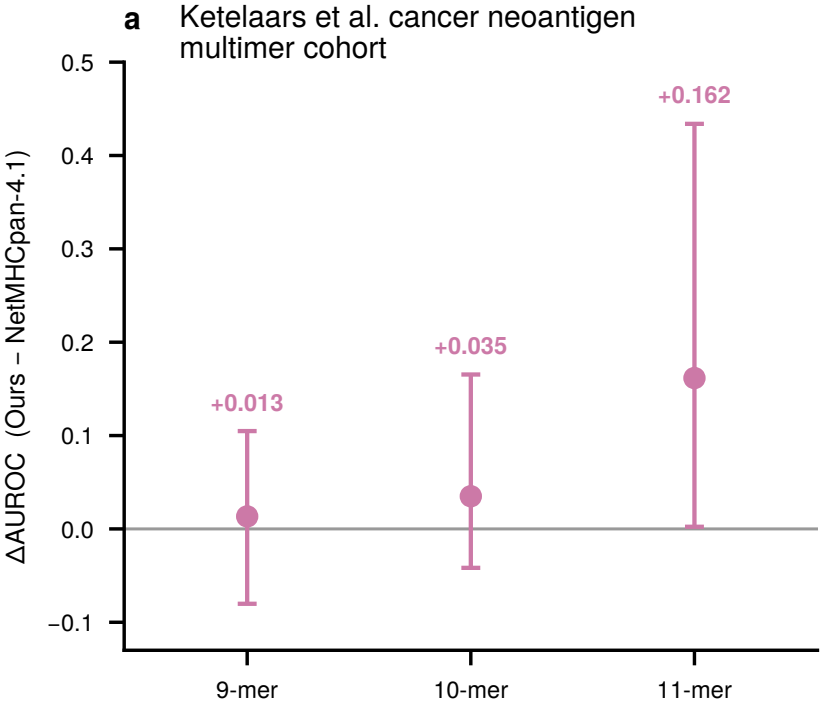
Performance by peptide length in an independent cancer-neoantigen cohort. **(a)** Difference in AUROC between iPepFoundAP and NetMHCpan-4.1 for 9-mer, 10-mer, and 11-mer peptides in the Ketelaars cancer-neoantigen multimer cohort. The *x*-axis shows peptide length, and the *y*-axis shows iPepFoundAP AUROCs minus NetMHCpan-4.1 AUROCs. Points show the observed differences, and error bars show 95% confidence intervals from a patient-level cluster bootstrap. The analysis included 8,095 peptides: 3,362 9-mers (22 positives), 2,461 10-mers (9 positives), and 2,272 11-mers (3 positives). Related to **Fig. 6**.

## Supplementary tables

**Supplementary Table S1:**
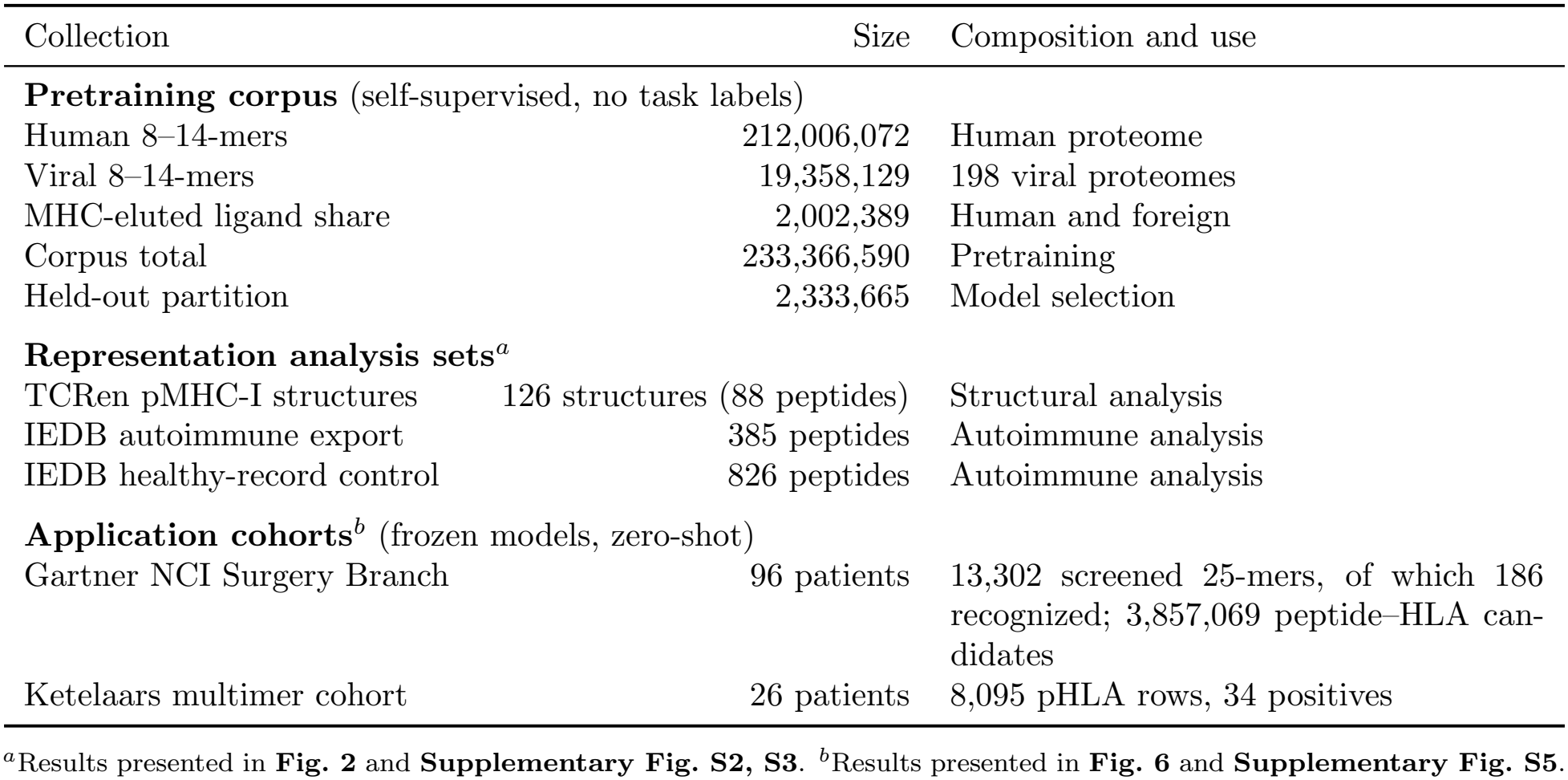
Pretraining corpus, application cohorts, and analysis sets.

**Supplementary Table S2:**
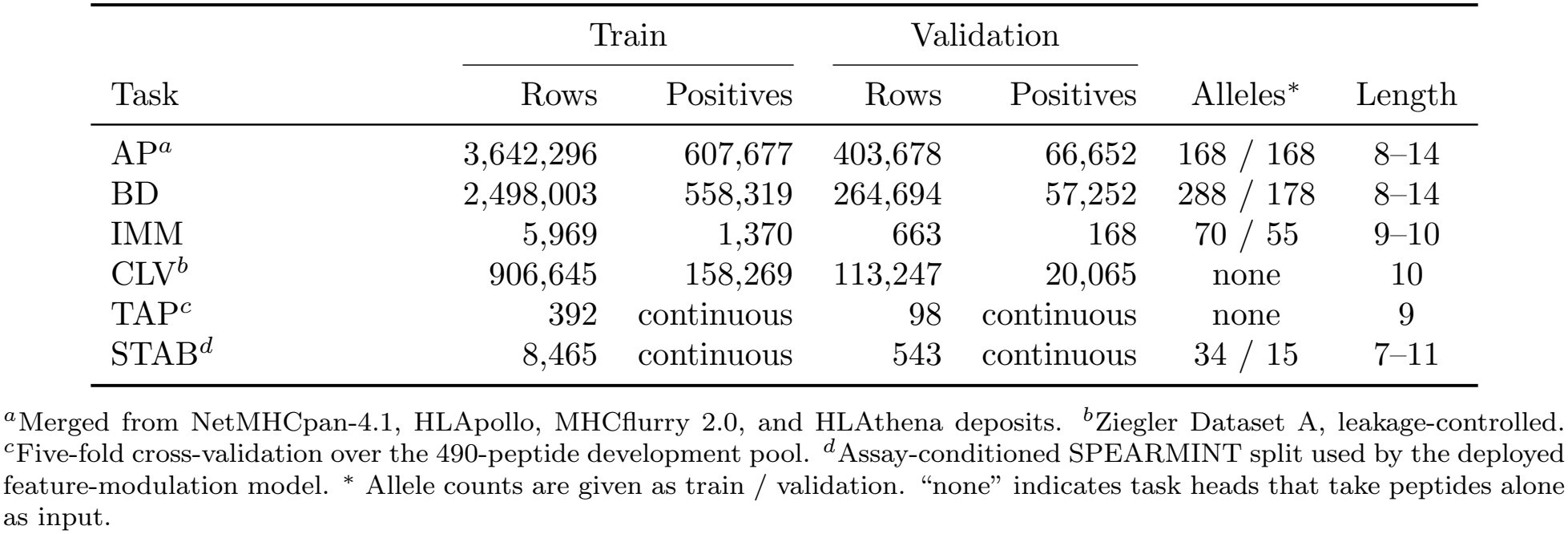
Training and validation splits for each downstream task.

**Supplementary Table S3:** Benchmark evaluation datasets for each pathway task.

| Task | Dataset | Rows (Samples) | Positives | Alleles | Metric |
|---|---|---|---|---|---|
| CLV | Ziegler Dataset A, test | 113,122 | 19,838 | none | AUROC |
| TAP | DeepTAP DS613<sup>*a*</sup> | 123 | continuous | none | Pearson, Spearman |
| BD | Anthem | 509,634 | 84,939 | 113 | AUPRC |
| BD | Bonsack HPV16 E6/E7 | 1,668 | 278 | 7 | AUPRC |
| STAB | IEDB SPEARMINT holdout | 1,133 | continuous | 27 | Spearman |
| STAB | SPEARMINT discovery | 2,700 | continuous | 71 | Spearman |
| AP | Pyke monoallelic | 802,893 | 38,233 | 25 | AUPRC |
| AP | BigMHC test, deposited<sup>*b*</sup> | 946,001 | 45,409 | 36 | AUPRC |
| AP | MUNIS test, deposited<sup>*c*</sup> | 250,296 | 41,671 | 24 | AUPRC |
| IMM | IEDB microbial antigens<sup>*d*</sup> | 2,345 | 1,701 | 86 | AUPRC |
| IMM | BigMHC neoepitope<sup>*e*</sup> | 923 | 195 | 54 | AUPRC, AUROC |
| IMM | MANAFEST subset | 824 | 165 | 43 | AUPRC, AUROC |
| IMM | NeoPrecis CEDAR | 450 | 181 | 49 | AUROC |

<sup>*a*</sup>DS613 contains 613 peptides in total, 435 from Daniel et al. and 178 from AntiJen. <sup>*b,c*</sup>The deposited train, validation, and test splits are retained for comparisons using the same data. <sup>*d*</sup>The HLApollo BM8 dataset. <sup>*e*</sup>Neoepitope collection containing data from NEPdb, Neopepsee, TESLA, and MANAFEST.

**Supplementary Table S4:** Autoimmune disease map.

| IEDB Disease field | Analysis label | Assay rows<sup>*a*</sup> | Peptides<sup>*b*</sup> | Analyzed peptides<sup>*c*</sup> |
|---|---|---|---|---|
| type 1 diabetes mellitus | type 1 diabetes | 601 | 203 | 194 |
| prediabetes syndrome<sup>†</sup> |  | 54 |  |  |
| psoriasis | psoriasis | 137 | 46 | 44 |
| narcolepsy | narcolepsy | 24 | 24 | 24 |
| multiple sclerosis | multiple sclerosis | 74 | 21 | 18 |
| experimental autoimmune en-cephalomyelitis (EAE)<sup>†</sup> |  | 5 |  |  |
| Graves’ disease, Graves disease | Graves’ disease | 24 | 17 | 17 |
| ankylosing spondylitis | ankylosing spondyli-tis | 69 | 15 | 15 |
| Behcet’s disease | Behcet’s disease | 37 | 11 | 10 |
| 15 further strings, below the display threshold | 14 labels | 130 | 48 | 47 |
| 24 retained strings | 21 labels | 1,155 | 385 | 369 |

<sup>*a*</sup>Positive T cell assays with a human epitope source, MHC class I restriction and a disease field matching one of 24 disease strings, restricted to 8–14-residue sequences containing only standard amino acids. <sup>*b*</sup>Unique peptide sequences among the qualifying assays. <sup>*c*</sup>Unique peptides remaining after excluding sequences observed only in modified form. <sup>†</sup>This disease string is grouped under the same analysis label of the row above. Its assay rows are reported on its own line, whereas its peptide counts are included in the above row’s peptide counts.

## References

1. Pishesha N, Harmand TJ, and Ploegh HL. A guide to antigen processing and presentation. Nature Reviews Immunology 2022; 22:751–64. doi: 10.1038/s41577-022-00707-2

2. Neefjes J, Jongsma MLM, Paul P, and Bakke O. Towards a systems understanding of MHC class I and MHC class II antigen presentation. Nature Reviews Immunology 2011; 11:823–36. doi: 10.1038/nri3084

3. Blum JS, Wearsch PA, and Cresswell P. Pathways of antigen processing. Annual Review of Immunology 2013; 31:443–73. doi: 10.1146/annurev-immunol-032712-095910

4. Grifoni A, Weiskopf D, Ramirez SI, Mateus J, Dan JM, Moderbacher CR, et al. Targets of T Cell Responses to SARS-CoV-2 Coronavirus in Humans with COVID-19 Disease and Unexposed Individuals. Cell 2020; 181:1489–1501.e15

5. Luksza M, Riaz N, Makarov V, Balachandran VP, Hellmann MD, Solovyov A, et al. A neoantigen fitness model predicts tumour response to checkpoint blockade immunotherapy. Nature 2017; 551:517–20

6. Chowell D, Morris LGT, Grigg CM, Weber JK, Samstein RM, Makarov V, et al. Patient HLA class I genotype influences cancer response to checkpoint blockade immunotherapy. Science 2018; 359:582–7. doi: 10.1126/science.aao4572

7. Ott PA, Hu Z, Keskin DB, Shukla SA, Sun J, Bozym DJ, et al. An immunogenic personal neoantigen vaccine for patients with melanoma. Nature 2017; 547:217–21

8. Sahin U, Derhovanessian E, Miller M, Kloke BP, Simon P, Löwer M, et al. Personalized RNA mutanome vaccines mobilize poly-specific therapeutic immunity against cancer. Nature 2017; 547:222–6

9. Weber JS, Carlino MS, Khattak A, Meniawy T, Ansstas G, Taylor MH, et al. Individualised neoantigen therapy mRNA-4157 (V940) plus pembrolizumab versus pembrolizumab monotherapy in resected melanoma (KEYNOTE-942): a randomised, phase 2b study. The Lancet 2024; 403:632–44

10. Rojas LA, Sethna Z, Soares KC, Olcese C, Pang N, Patterson E, et al. Personalized RNA neoantigen vaccines stimulate T cells in pancreatic cancer. Nature 2023; 618:144–50

11. Wells DK, Buuren MM van, Dang KK, Hubbard-Lucey VM, Sheehan KCF, Campbell KM, et al. Key Parameters of Tumor Epitope Immunogenicity Revealed Through a Consortium Approach Improve Neoantigen Prediction. Cell 2020; 183:818–834.e13

12. Schumacher TN and Schreiber RD. Neoantigens in cancer immunotherapy. Science 2015; 348:69–74. doi: 10.1126/science.aaa4971

13. Abelin JG, Keskin DB, Sarkizova S, Hartigan CR, Zhang W, Sidney J, et al. Mass Spectrometry Profiling of HLA-Associated Peptidomes in Mono-allelic Cells Enables More Accurate Epitope Prediction. Immunity 2017; 46:315–26

14. Sarkizova S, Klaeger S, Le PM, Li LW, Oliveira G, Keshishian H, et al. A large peptidome dataset improves HLA class I epitope prediction across most of the human population. Nature Biotechnology 2020; 38:199–209

15. Tadros DM, Eggenschwiler S, Racle J, and Gfeller D. The MHC Motif Atlas: a database of MHC binding specificities and ligands. Nucleic Acids Research 2023; 51:D428–D437. doi: 10.1093/nar/gkac965

16. Koşaloğlu-Yalçin Z, Blazeska N, Vita R, Carter H, Nielsen M, Schoenberger S, et al. The Cancer Epitope Database and Analysis Resource (CEDAR). Nucleic Acids Research 2023; 51:D845–D852. doi: 10.1093/nar/gkac902

17. Vita R, Mahajan S, Overton JA, Dhanda SK, Martini S, Cantrell JR, et al. The Immune Epitope Database (IEDB): 2018 update. Nucleic Acids Research 2019; 47:D339–D343. doi: 10.1093/nar/gky1006

18. Nielsen M, Lundegaard C, Blicher T, Lamberth K, Harndahl M, Justesen S, et al. NetMHCpan, a Method for Quantitative Predictions of Peptide Binding to Any HLA-A and -B Locus Protein of Known Sequence. PLOS ONE 2007; 2:1–10. doi: 10.1371/journal.pone.0000796

19. Reynisson B, Alvarez B, Paul S, Peters B, and Nielsen M. NetMHCpan-4.1 and NetMHCIIpan-4.0: improved predictions of MHC antigen presentation by concurrent motif deconvolution and integration of MS MHC eluted ligand data. Nucleic Acids Research 2020; 48:W449–W454. doi: 10.1093/nar/gkaa379

20. Thrift WJ, Lounsbury NW, Broadwell Q, Heidersbach A, Freund E, Abdolazimi Y, et al. Towards designing improved cancer immunotherapy targets with a peptide-MHC-I presentation model, HLApollo. Nature Communications 2024; 15:10752

21. Zhao Y, Yu J, Su Y, Shu Y, Ma E, Wang J, et al. A unified deep framework for peptide–major histocompatibility complex–T cell receptor binding prediction. Nature Machine Intelligence 2025; 7:650–60

22. Yu C, Fang X, Tian S, and Liu H. A unified cross-attention model for predicting antigen binding specificity to both HLA and TCR molecules. Nature Machine Intelligence 2025; 7:278–92

23. Albert BA, Yang Y, Shao XM, Singh D, Smith KN, Anagnostou V, et al. Deep neural networks predict class I major histocompatibility complex epitope presentation and transfer learn neoepitope immunogenicity. Nature Machine Intelligence 2023; 5:861–72

24. Wohlwend J, Nathan A, Shalon N, Crain CR, Tano-Menka R, Goldberg B, et al. Deep learning enhances the prediction of HLA class I-presented CD8+ T cell epitopes in foreign pathogens. Nature Machine Intelligence 2025; 7:232–43

25. Lin Z, Akin H, Rao R, Hie B, Zhu Z, Lu W, et al. Evolutionary-scale prediction of atomic-level protein structure with a language model. Science 2023; 379:1123–30

26. Keşmir C, Nussbaum AK, Schild H, Detours V, and Brunak S. Prediction of proteasome cleavage motifs by neural networks. Protein Engineering 2002; 15:287–96. doi: 10.1093/protein/15.4.287

27. Nielsen M, Lundegaard C, Lund O, and Keşmir C. The role of the proteasome in generating cytotoxic T-cell epitopes: insights obtained from improved predictions of proteasomal cleavage. Immunogenetics 2005; 57:33–41

28. Amengual-Rigo P and Guallar V. NetCleave: an open-source algorithm for predicting C-terminal antigen processing for MHC-I and MHC-II. Scientific Reports 2021; 11:13126

29. Weeder BR, Wood MA, Li E, Nellore A, and Thompson RF. pepsickle rapidly and accurately predicts proteasomal cleavage sites for improved neoantigen identification. Bioinformatics 2021; 37:3723–33. doi: 10.1093/bioinformatics/btab628

30. Ziegler I, Ma B, Bischl B, Schubert B, and Dorigatti E. Enhancing Multi-Epitope Vaccine Effectiveness Through State-of-the-Art Proteasomal Cleavage Prediction With Deep Learning. 2025 IEEE International Conference on Bioinformatics and Biomedicine (BIBM). 2025 :5123–30. doi: 10.1109/BIBM66473.2025.11356154

31. Zhang X, Wu J, Baeza J, Gu K, Zheng Y, Chen S, et al. DeepTAP: An RNN-based method of TAP-binding peptide prediction in the selection of tumor neoantigens. Computers in Biology and Medicine 2023; 164:107247. doi: 10.1016/j.compbiomed.2023.107247

32. Kalemati M, Darvishi S, and Koohi S. CapsNet-MHC predicts peptide-MHC class I binding based on capsule neural networks. Communications Biology 2023; 6:492

33. O’Donnell TJ, Rubinsteyn A, and Laserson U. MHCflurry 2.0: Improved Pan-Allele Prediction of MHC Class I-Presented Peptides by Incorporating Antigen Processing. Cell Systems 2020; 11:42–48.e7

34. Hu Y, Wang Z, Hu H, Wan F, Chen L, Xiong Y, et al. ACME: pan-specific peptide–MHC class I binding prediction through attention-based deep neural networks. Bioinformatics 2019; 35:4946–54. doi: 10.1093/bioinformatics/btz427

35. Chu Y, Zhang Y, Wang Q, Zhang L, Wang X, Wang Y, et al. A transformer-based model to predict peptide–HLA class I binding and optimize mutated peptides for vaccine design. Nature Machine Intelligence 2022; 4:300–11

36. Shao XM, Bhattacharya R, Huang J, Sivakumar IA, Tokheim C, Zheng L, et al. High-Throughput Prediction of MHC Class I and II Neoantigens with MHCnuggets. Cancer Immunology Research 2020; 8:396–408. doi: 10.1158/2326-6066.CIR-19-0464

37. Rasmussen M, Fenoy E, Harndahl M, Kristensen AB, Nielsen IK, Nielsen M, et al. Pan-Specific Prediction of Peptide–MHC Class I Complex Stability, a Correlate of T Cell Immunogenicity. The Journal of Immunology 2016; 197:1517–24. doi: 10.4049/jimmunol.1600582

38. Fasoulis R, Rigo MM, Antunes DA, Paliouras G, and Kavraki LE. Transfer learning improves pMHC kinetic stability and immunogenicity predictions. ImmunoInformatics 2024; 13:100030. doi: 10.1016/j.immuno.2023.100030

39. Karthikeyan D, Vincent B, and Rubinsteyn A. Peptide:MHC Binding Stability Prediction Using Protein Language Models. bioRxiv 2026

40. Tadros DM, Racle J, and Gfeller D. Predicting MHC-I ligands across alleles and species: how far can we go? Genome Medicine 2025; 17:25

41. Gfeller D, Schmidt J, Croce G, Guillaume P, Bobisse S, Genolet R, et al. Improved predictions of antigen presentation and TCR recognition with MixMHCpred2.2 and PRIME2.0 reveal potent SARS-CoV-2 CD8+ T-cell epitopes. Cell Systems 2023; 14:72–83.e5

42. Lee KH, Sears TJ, Zanetti M, and Carter H. NeoPrecis: enhancing immunotherapy response prediction through integration of qualified immunogenicity and clonality-aware neoantigen landscapes. Nature Communications 2026; 17:1966

43. Wan YtR, Koşaloğlu-Yalçin Z, Peters B, and Nielsen M. A large-scale study of peptide features defining immunogenicity of cancer neo-epitopes. NAR Cancer 2024; 6:zcae002. doi: 10.1093/narcan/zcae002

44. Rives A, Meier J, Sercu T, Goyal S, Lin Z, Liu J, et al. Biological structure and function emerge from scaling unsupervised learning to 250 million protein sequences. Proceedings of the National Academy of Sciences 2021; 118:e2016239118. doi: 10.1073/pnas.2016239118

45. Elnaggar A, Heinzinger M, Dallago C, Rehawi G, Wang Y, Jones L, et al. ProtTrans: Toward Understanding the Language of Life Through Self-Supervised Learning. IEEE Transactions on Pattern Analysis and Machine Intelligence 2022; 44:7112–27. doi: 10.1109/TPAMI.2021.3095381

46. Kersh GJ, Miley MJ, Nelson CA, Grakoui A, Horvath S, Donermeyer DL, et al. Structural and Functional Consequences of Altering a Peptide MHC Anchor Residue. The Journal of Immunology 2001; 166:3345–54. doi: 10.4049/jimmunol.166.5.3345

47. Madura F, Rizkallah PJ, Holland CJ, Fuller A, Bulek A, Godkin AJ, et al. Structural basis for ineffective T-cell responses to MHC anchor residue-improved “heteroclitic” peptides. European Journal of Immunology 2015; 45:584–91. doi: 10.1002/eji.201445114

48. Jumper J, Evans R, Pritzel A, Green T, Figurnov M, Ronneberger O, et al. Highly accurate protein structure prediction with AlphaFold. Nature 2021; 596:583–9

49. Abramson J, Adler J, Dunger J, Evans R, Green T, Pritzel A, et al. Accurate structure prediction of biomolecular interactions with AlphaFold 3. Nature 2024; 630:493–500

50. Karnaukhov VK, Shcherbinin DS, Chugunov AO, Chudakov DM, Efremov RG, Zvyagin IV, et al. Structure-based prediction of T cell receptor recognition of unseen epitopes using TCRen. Nature Computational Science 2024; 4:510–21

51. Berman HM, Westbrook J, Feng Z, Gilliland G, Bhat TN, Weissig H, et al. The Protein Data Bank. Nucleic Acids Research 2000; 28:235–42. doi: 10.1093/nar/28.1.235

52. Varadi M, Anyango S, Deshpande M, Nair S, Natassia C, Yordanova G, et al. AlphaFold Protein Structure Database: massively expanding the structural coverage of protein-sequence space with high-accuracy models. Nucleic Acids Research 2022; 50:D439–D444. doi: 10.1093/nar/gkab1061

53. Pyke RM, Mellacheruvu D, Dea S, Abbott C, Zhang SV, Phillips NA, et al. Precision Neoantigen Discovery Using Large-Scale Immunopeptidomes and Composite Modeling of MHC Peptide Presentation. Molecular & Cellular Proteomics 2023; 22

54. Ullanat V, Jing B, Sledzieski S, and Berger B. Learning the language of protein-protein interactions. Nature Communications 2026; 17:1199

55. Akiba T, Sano S, Yanase T, Ohta T, and Koyama M. Optuna: A next-generation hyperparameter optimization framework. Proceedings of the 25th ACM SIGKDD international conference on knowledge discovery & data mining. 2019 :2623–31

56. Xia J, Bai P, Fan W, Li Q, Li Y, Wang D, et al. NEPdb: A Database of T-Cell Experimentally-Validated Neoantigens and Pan-Cancer Predicted Neoepitopes for Cancer Immunotherapy. Frontiers in Immunology 2021; 12. doi: 10.3389/fimmu.2021.644637

57. Kim S, Kim HS, Kim E, Lee MG, Shin EC, Paik S, et al. Neopepsee: accurate genome-level prediction of neoantigens by harnessing sequence and amino acid immunogenicity information. Annals of Oncology 2018; 29:1030–6

58. Danilova L, Anagnostou V, Caushi JX, Sidhom JW, Guo H, Chan HY, et al. The Mutation-Associated Neoantigen Functional Expansion of Specific T Cells (MAN-AFEST) Assay: A Sensitive Platform for Monitoring Antitumor Immunity. Cancer Immunology Research 2018; 6:888–99. doi: 10.1158/2326-6066.CIR-18-0129

59. Kyte J and Doolittle RF. A simple method for displaying the hydropathic character of a protein. Journal of Molecular Biology 1982; 157:105–32. doi: 10.1016/0022-2836(82)90515-0

60. Tran E, Robbins PF, Lu YC, Prickett TD, Gartner JJ, Jia L, et al. T-Cell Transfer Therapy Targeting Mutant KRAS in Cancer. New England Journal of Medicine 2016; 375:2255–62. doi: 10.1056/NEJMoa1609279

61. Sim MJW, Lu J, Spencer M, Hopkins F, Tran E, Rosenberg SA, et al. High-affinity oligoclonal TCRs define effective adoptive T cell therapy targeting mutant KRAS-G12D. Proceedings of the National Academy of Sciences 2020; 117:12826–35. doi: 10.1073/pnas.1921964117

62. Gartner JJ, Parkhurst MR, Gros A, Tran E, Jafferji MS, Copeland A, et al. A machine learning model for ranking candidate HLA class I neoantigens based on known neoepitopes from multiple human tumor types. Nature Cancer 2021; 2:563–74

63. Müller M, Huber F, Arnaud M, Kraemer AI, Altimiras ER, Michaux J, et al. Machine learning methods and harmonized datasets improve immunogenic neoantigen prediction. Immunity 2023; 56:2650–2663.e6

64. Ketelaars SLC, Buuren MM van, Gangaev A, Rooij N van, Patiwael S, Hoefakker K, et al. Properties of CD8 T-cell-recognized neoantigens in different tumor types. Immuno-Oncology and Technology 2025; 27

65. Binder A, Montavon G, Lapuschkin S, Müller K, and Samek W. Layer-Wise Relevance Propagation for Neural Networks with Local Renormalization Layers. Artificial Neural Networks and Machine Learning - ICANN 2016 - 25th International Conference on Artificial Neural Networks, Barcelona, Spain, September 6-9, 2016, Proceedings, Part II. Ed. by Villa AEP, Masulli P, and Rivero AJP. Vol. 9887. Lecture Notes in Computer Science. Springer, 2016 :63–71. doi: 10.1007/978-3-319-44781-0\_8

66. O’Brien H, Salm M, Morton LT, Szukszto M, O’Farrell F, Boulton C, et al. Breaking the performance ceiling for neoantigen immunogenicity prediction. Nature Cancer 2023 Dec; 4:1618–21

67. Mørk SK, Kadivar M, Bol KF, Draghi A, Westergaard MCW, Skadborg SK, et al. Personalized therapy with peptide-based neoantigen vaccine (EVX-01) including a novel adjuvant, CAF®09b, in patients with metastatic melanoma. OncoImmunology 2022; 11. PMID: 35036074:2023255. doi: 10.1080/2162402X.2021.2023255

68. Sahin U, Schmidt M, Derhovanessian E, Cortini A, Vogler I, Omokoko T, et al. Individualized mRNA vaccines evoke durable T cell immunity in adjuvant TNBC. Nature 2026 Mar; 651:1088–96

69. Mohammed F, Cobbold M, Zarling AL, Salim M, Barrett-Wilt GA, Shabanowitz J, et al. Phosphorylation-dependent interaction between antigenic peptides and MHC class I: a molecular basis for the presentation of transformed self. Nature Immunology 2008; 9:1236–43

70. Cobbold M, Peña HDL, Norris A, Polefrone JM, Qian J, English AM, et al. MHC Class I–Associated Phosphopeptides Are the Targets of Memory-like Immunity in Leukemia. Science Translational Medicine 2013; 5:203ra125–203ra125. doi: 10.1126/scitranslmed.3006061

71. Consortium TU. UniProt: the Universal Protein Knowledgebase in 2025. Nucleic Acids Research 2025; 53:D609–D617. doi: 10.1093/nar/gkae1010

72. O’Leary NA, Wright MW, Brister JR, Ciufo S, Haddad D, McVeigh R, et al. Reference sequence (RefSeq) database at NCBI: current status, taxonomic expansion, and functional annotation. Nucleic Acids Research 2016; 44:D733–D745

73. Vaswani A, Shazeer N, Parmar N, Uszkoreit J, Jones L, Gomez AN, et al. Attention is All you Need. Advances in Neural Information Processing Systems 30: Annual Conference on Neural Information Processing Systems 2017, December 4-9, 2017, Long Beach, CA, USA. Ed. by Guyon I, Luxburg U von, Bengio S, Wallach HM, Fergus R, Vishwanathan SVN, et al. 2017 :5998–6008

74. Devlin J, Chang M, Lee K, and Toutanova K. BERT: Pre-training of Deep Bidirectional Transformers for Language Understanding. Proceedings of the 2019 Conference of the North American Chapter of the Association for Computational Linguistics: Human Language Technologies, NAACL-HLT 2019, Minneapolis, MN, USA, June 2-7, 2019, Volume 1 (Long and Short Papers). Ed. by Burstein J, Doran C, and Solorio T. Association for Computational Linguistics, 2019 :4171–86. doi: 10.18653/V1/N19-1423

75. Loshchilov I and Hutter F. Decoupled Weight Decay Regularization. 7th International Conference on Learning Representations, ICLR 2019, New Orleans, LA, USA, May 6-9, 2019. OpenReview.net, 2019

76. Micikevicius P, Narang S, Alben J, Diamos GF, Elsen E, García D, et al. Mixed Precision Training. 6th International Conference on Learning Representations, ICLR 2018, Vancouver, BC, Canada, April 30 - May 3, 2018, Conference Track Proceedings. OpenReview.net, 2018

77. Loshchilov I and Hutter F. SGDR: Stochastic Gradient Descent with Warm Restarts. 5th International Conference on Learning Representations, ICLR 2017, Toulon, France, April 24-26, 2017, Conference Track Proceedings. OpenReview.net, 2017

78. Hoof I, Peters B, Sidney J, Pedersen LE, Sette A, Lund O, et al. NetMHCpan, a method for MHC class I binding prediction beyond humans. Immunogenetics 2009 Jan; 61:1–13

79. Huber PJ. Robust estimation of a location parameter. The Annals of Mathematical Statistics 1964; 35:73–101

80. Perez E, Strub F, Vries H de, Dumoulin V, and Courville AC. FiLM: Visual Reasoning with a General Conditioning Layer. Proceedings of the Thirty-Second AAAI Conference on Artificial Intelligence, (AAAI-18), the 30th innovative Applications of Artificial Intelligence (IAAI-18), and the 8th AAAI Symposium on Educational Advances in Artificial Intelligence (EAAI-18), New Orleans, Louisiana, USA, February 2-7, 2018. Ed. by McIlraith SA and Weinberger KQ. AAAI Press, 2018 :3942–51. doi: 10.1609/AAAI.V32I1.11671

81. Diez-Rivero CM, Chenlo B, Zuluaga P, and Reche PA. Quantitative modeling of peptide binding to TAP using support vector machine. Proteins: Structure, Function, and Bioinformatics 2010; 78:63–72. doi: 10.1002/prot.22535

82. Pedregosa F, Varoquaux G, Gramfort A, Michel V, Thirion B, Grisel O, et al. Scikit-learn: Machine Learning in Python. J. Mach. Learn. Res. 2011; 12:2825–30. doi: 10.5555/1953048.2078195

83. Friedman JH. Greedy function approximation: A gradient boosting machine. The Annals of Statistics 2001; 29:1189–232. doi: 10.1214/aos/1013203451

84. Daniel S, Brusic V, Caillat-Zucman S, Petrovsky N, Harrison L, Riganelli D, et al. Relationship Between Peptide Selectivities of Human Transporters Associated with Antigen Processing and HLA Class I Molecules. The Journal of Immunology 1998; 161:617–24. doi: 10.4049/jimmunol.161.2.617

85. Toseland CP, Clayton DJ, McSparron H, Hemsley SL, Blythe MJ, Paine K, et al. AntiJen: a quantitative immunology database integrating functional, thermodynamic, kinetic, biophysical, and cellular data. en. Immunome Res 2005; 1:4

86. Kim Y, Sidney J, Buus S, Sette A, Nielsen M, and Peters B. Dataset size and composition impact the reliability of performance benchmarks for peptide-MHC binding predictions. BMC Bioinformatics 2014; 15:241

87. Mei S, Li F, Xiang D, Ayala R, Faridi P, Webb GI, et al. Anthem: a user customised tool for fast and accurate prediction of binding between peptides and HLA class I molecules. Briefings in Bioinformatics 2021; 22:bbaa415. doi: 10.1093/bib/bbaa415

88. Bonsack M, Hoppe S, Winter J, Tichy D, Zeller C, Küpper MD, et al. Performance Evaluation of MHC Class-I Binding Prediction Tools Based on an Experimentally Validated MHC–Peptide Binding Data Set. Cancer Immunology Research 2019; 7:719–36. doi: 10.1158/2326-6066.CIR-18-0584

89. Atchley WR, Zhao J, Fernandes AD, and Drüke T. Solving the protein sequence metric problem. Proceedings of the National Academy of Sciences 2005; 102:6395–400. doi: 10.1073/pnas.0408677102

90. Jurtz V, Paul S, Andreatta M, Marcatili P, Peters B, and Nielsen M. NetMHCpan-4.0: Improved Peptide–MHC Class I Interaction Predictions Integrating Eluted Ligand and Peptide Binding Affinity Data. The Journal of Immunology 2017; 199:3360–8. doi: 10.4049/jimmunol.1700893

91. Marcu A, Bichmann L, Kuchenbecker L, Kowalewski DJ, Freudenmann LK, Backert L, et al. HLA Ligand Atlas: a benign reference of HLA-presented peptides to improve T-cell-based cancer immunotherapy. Journal for ImmunoTherapy of Cancer 2021; 9:e002071. doi: 10.1136/jitc-2020-002071

92. Sidney J, Peters B, Frahm N, Brander C, and Sette A. HLA class I supertypes: a revised and updated classification. BMC Immunology 2008; 9:1

93. Yu W, Jiang N, Ebert PJR, Kidd BA, Müller S, Lund PJ, et al. Clonal Deletion Prunes but Does Not Eliminate Self-Specific αβ CD8+ T Lymphocytes. Immunity 2015; 42:929–41

94. Cock PJA, Antao T, Chang JT, Chapman BA, Cox CJ, Dalke A, et al. Biopython: freely available Python tools for computational molecular biology and bioinformatics. Bioinformatics 2009; 25:1422–3. doi: 10.1093/bioinformatics/btp163

95. Kabsch W and Sander C. Dictionary of protein secondary structure: Pattern recognition of hydrogen-bonded and geometrical features. Biopolymers 1983; 22:2577–637. doi: 10.1002/bip.360221211

96. Kidera A, Konishi Y, Oka M, Ooi T, and Scheraga HA. Statistical analysis of the physical properties of the 20 naturally occurring amino acids. Journal of Protein Chemistry 1985; 4:23–55

